# Mammalian gene regulatory information transfers to plants through deep learning

**DOI:** 10.64898/2026.12.09.772491

**Authors:** Nicholas A. Johnson, Michael Bernhofer, Emir Islamovic, Robert VanBuren, Jeffrey K. Conner, Ning Jiang, Brent P. Murphy, Eric L. Patterson

**Affiliations:** Department of Plant, Soil and Microbial Sciences, Michigan State University, East Lansing, MI 48824, USA; Genetics and Genome Sciences Program, Michigan State University, East Lansing, MI 48824, USA; Ecology, Evolution, and Behavior Program, Michigan State University, East Lansing, MI 48824, USA; BASF SE, Agricultural Center Limburgerhof, 67117 Limburgerhof, Germany; BASF Corporation, Research Triangle Park, NC 27709, USA; Department of Plant Biology, Michigan State University, East Lansing, MI 48824, USA; Kellogg Biological Station, Michigan State University, Hickory Corners, MI 49060, USA; Department of Horticulture, Michigan State University, East Lansing, MI 48824, USA

**Author notes:** **Correspondence:** Nicholas A. Johnson, Brent P. Murphy, and Eric L. Patterson. Institute for Genomic Diversity, Cornell University, Ithaca, NY 14853, USA. These authors jointly supervised this work: Michael Bernhofer, Brent P. Murphy and Eric L. Patterson.

## Abstract

Whether gene regulatory information can transfer across the deep evolutionary divide between mammals and plants remains untested. Here, we evaluated a sequence-based deep learning model pre-trained on human and mouse functional genomic data for transfer to plants, where comparable datasets remain limited. Across 176 *Arabidopsis thaliana* regulatory datasets, best-matching mammalian zero-shot predictions yielded a median Pearson’s *r* of 0.196 versus 0.053 after genomic-window shuffling, with strongest correspondence for active histone marks. Fine-tuning increased median Pearson’s *r* to 0.75, outperforming training from scratch across all 176 datasets. Fine-tuning with one ATAC-seq and one ChIP-seq dataset approached full-training-set performance. Subsequent zero-shot transfer from *A. thaliana* to *Arabidopsis lyrata* enabled prioritization of gene-associated regions marked by H3K4me3 and H3K27me3 (average precision of 0.876 and 0.625, respectively). These results show that mammalian regulatory information remains informative in plants, can be efficiently adapted to plants with limited data, and subsequently transfers across plant species.

## Main

Understanding how genomic sequence encodes gene regulation remains a central challenge in genome biology. In plants, cis-regulatory sequences shape gene expression underlying development, environmental responses, and agronomically important traits, yet experimentally mapping regulatory activity across tissues, conditions, and species remains costly and labor-intensive^1^. Although modern genome sequencing has produced thousands of plant genome assemblies and corresponding coding-element annotations^2^, functional genomic datasets for assessing chromatin accessibility, transcription factor binding, histone modifications, and transcription remain concentrated in model plants^3–5^. This imbalance leaves regulatory regions poorly characterized across most plant genomes and limits our ability to interpret how non-coding sequence contributes to gene regulation and phenotype.

Sequence-based deep learning offers a potential solution. Trained on genomic sequence and functional genomic data, these models can predict quantitative profiles of gene regulation directly from sequence^6,7^. Such approaches have increasingly been applied in plants but have relied on plant-specific regulatory datasets or large-scale pretraining across plant genomes^8,9^. In contrast, mammals benefit from extensive functional genomic resources^10,11^ and mature sequence-to-function models^12–15^ trained across thousands of experimental datasets. These resources could provide a powerful source of prior regulatory knowledge that can be transferred to species with limited functional data. However, whether regulatory information learned in mammals remains predictive across the deep evolutionary divergence between mammals and plants remains untested.

Plants and mammals diverged more than one billion years ago^16^ and differ substantially in genome architecture, transcription-factor repertoires, and regulatory organization^17^. Nevertheless, they share fundamental eukaryotic processes including nucleosome organization, histone modification, chromatin accessibility, and RNA polymerase II-mediated transcription^18–20^. If sequence features associated with these processes are sufficiently conserved, models trained on mammalian regulatory data could provide a useful starting point for predicting regulatory activity in plants.

We present Phytoformer, a framework for evaluating and adapting Enformer^12^, a long-context regulatory model pretrained exclusively on human and mouse functional genomic data, in any species. Using 176 *Arabidopsis thaliana* regulatory datasets spanning chromatin accessibility, histone modifications, and transcription, we show that mammalian-trained models retain predictive regulatory information in plants, that this information can be efficiently adapted with remarkably little plant data, and that the resulting models transfer zero-shot to *Arabidopsis lyrata*. Together, these findings establish deep evolutionary transfer as a viable strategy for extending sequence-to-function prediction to species with limited functional genomic data.

## Results

### Workflow and curated *Arabidopsis thaliana* gene regulatory dataset

To standardize preprocessing and evaluation of plant regulatory datasets, we developed a containerized, human and AI agent accessible Enformer^12^ workflow for 1) dataset generation, 2) model fine-tuning, and 3) zero-shot prediction, which we refer to here as Phytoformer (Extended Data Fig. 1; Code Availability). To test this workflow, we curated 176 publicly available *Arabidopsis thaliana* ‘Columbia-0’ datasets, comprising 64 Assay for Transposase Accessible Chromatin using sequencing (ATAC-seq) datasets, 109 Chromatin immunoprecipitation DNA-sequencing (ChIP-seq) datasets spanning multiple histone modifications, and 3 Cap Analysis of Gene Expression with sequencing (CAGE-seq) datasets (Supplementary Table 1). These preprocessed datasets, referred to as “tracks” by the Enformer authors, span diverse tissues, developmental stages, and environmental conditions, providing broad coverage of *A. thaliana* gene regulatory activity; representing a uniquely large and uniformly processed plant gene regulatory compendium compatible with long-range, sequence-based deep learning models.

### Mammalian gene regulatory patterns transfer into *Arabidopsis thaliana*

We first tested whether regulatory information learned from mammalian genomes is detectable in plants without any plant-specific training (zero-shot prediction). We applied the human Enformer output head directly to the *A. thaliana* TAIR10^21^ genome and compared each of 176 observed plant tracks with all 5,313 human outputs, yielding 935,088 pairwise correlations. Correspondence was generally weak (median Pearson *r*=0.025), but the distribution contained a pronounced positive tail that was largely absent after genomic window shuffling (Fig. 1a). For example, 9.37% of observed comparisons exceeded *r*=0.1 compared with 0.009% after shuffling, indicating that positive correspondence was concentrated among a subset of genomically aligned mammalian and plant regulatory signals.

**Fig. 1:**
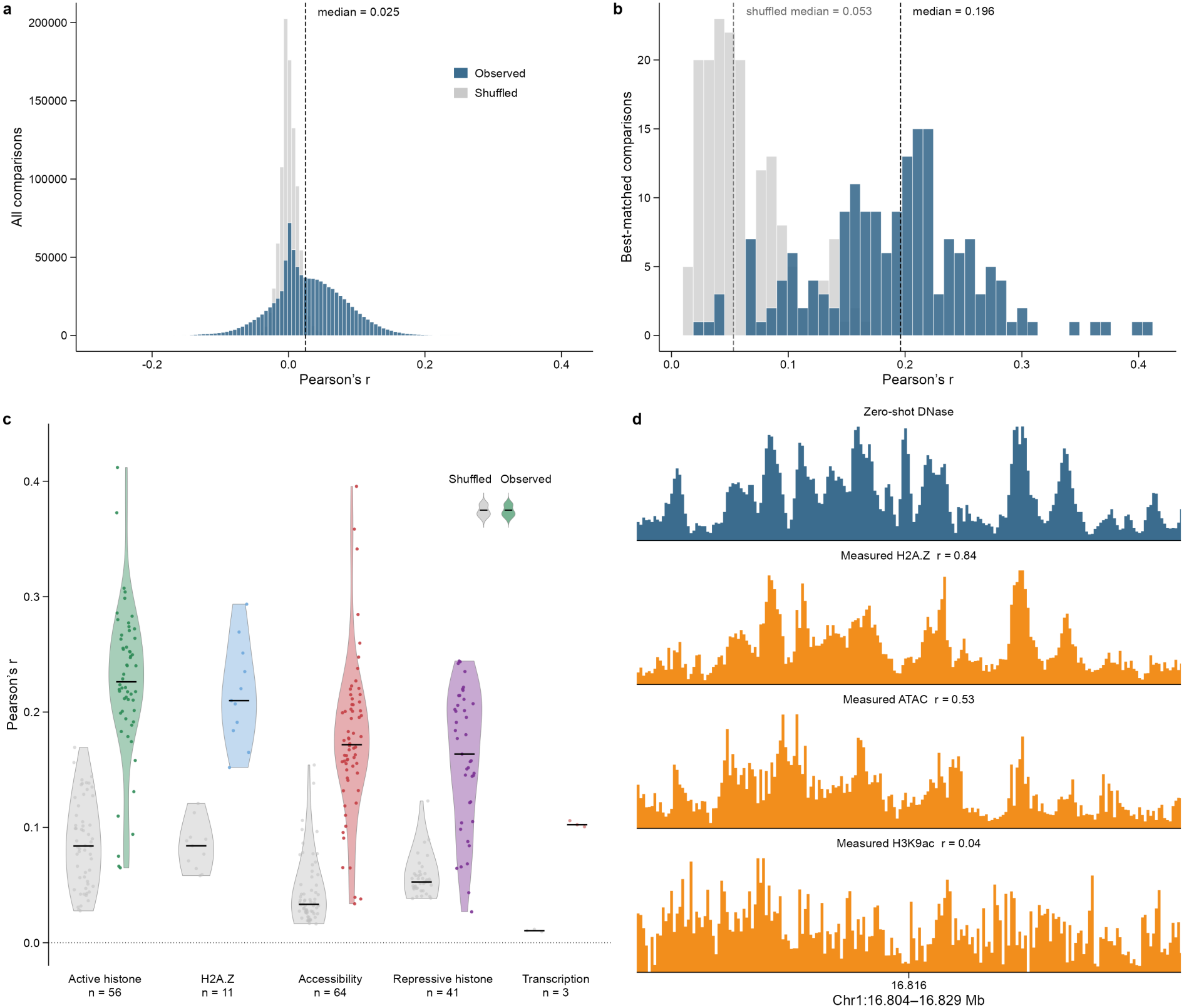
Mammalian gene regulatory information transfers to *Arabidopsis thaliana*. **a**, Distribution of pairwise Pearson correlations between zero-shot predictions from 5,313 human Enformer output tracks and 176 observed *A. thaliana* regulatory tracks (935,088 comparisons). The observed distribution (blue) is shown together with a null distribution generated by disrupting genomic correspondence through window shuffling (gray). The dashed line indicates the median observed Pearson’s *r* for the observed distribution. **b**, Distribution of the best-matching human output for each of the 176 *A. thaliana* tracks, defined as the human output with the highest Pearson’s *r*. The observed best-match distribution (blue) is compared with the corresponding shuffled null (gray), obtained by applying the identical maximum-selection procedure across all 5,313 human outputs after genomic window shuffling. Dashed lines indicate the observed and shuffled medians. **c**, Observed and shuffled best-match Pearson correlations grouped by *A. thaliana* regulatory feature. For each feature class, colored violins show observed best-match correlations and gray violins show the corresponding shuffled best-match null obtained using the same maximum-selection procedure as in **b**. Points denote individual tracks and horizontal bars indicate medians. Sample sizes indicate the number of *A. thaliana* tracks in each feature class and apply to each observed–shuffled pair. One generic total-H3 track was excluded because it could not be assigned to one of the regulatory feature classes, leaving 175 tracks. **d**, Representative zero-shot and measured regulatory profiles across a common 25-kb interval on chromosome 1 (Chr1:16.804–16.829 Mb). The same zero-shot human DNase prediction is shown above measured *A. thaliana* H2A.Z, ATAC and H3K9ac profiles. Pearson’s *r* values indicate correlation between each measured profile and the zero-shot prediction within the displayed genomic interval.

We next identified the highest-correlating human output for each *Arabidopsis* target. Median best-match correlation increased to *r*=0.196 (Fig. 1b), with 89.2% of plant targets having at least one mammalian output with *r* > 0.1. To account for selecting the maximum among 5,313 candidate outputs, we repeated the identical procedure after genomic shuffling. The observed best-match distribution remained substantially higher than the shuffled null (median *r*=0.196 versus 0.053), with observed maxima exceeding their shuffled counterparts for 93.2% of plant targets.

Observed best-match correlations differed among plant regulatory tracks grouped by biological class (category-label permutation *P* = 5.0 × 10⁻⁵; Fig. 1c). Median best-match correlations were highest for active histone marks (*r* = 0.226) and H2A.Z (*r* = 0.210), followed by accessibility (*r* = 0.172), H3K27me3 (*r* = 0.164), and transcription (*r* = 0.102; three tracks). Across biological classes, observed best-match correlations exceeded their corresponding shuffled distributions, indicating that elevated correlations were not explained by maximum selection alone. Best-matching human track outputs were also frequently not equivalent to their *Arabidopsis* targets, where 71 of 176 tracks (40.3%) selected a human output from a different sequencing method, and only 30 of 175 classified tracks (17.1%) selected an output from the corresponding biological class. Further analysis of human output biological classes revealed cross-class associations that persisted after equalizing output counts (Extended data Figs. 2 and 3). Moreover, five mammalian outputs accounted for 119 of 176 best matches (67.6%; Extended Data Fig. 4). Together, these analyses revealed heterogeneous cross-species correspondence that was concentrated among particular mammalian outputs rather than restricted to equivalent biological or assay class.

**Fig. 2:**
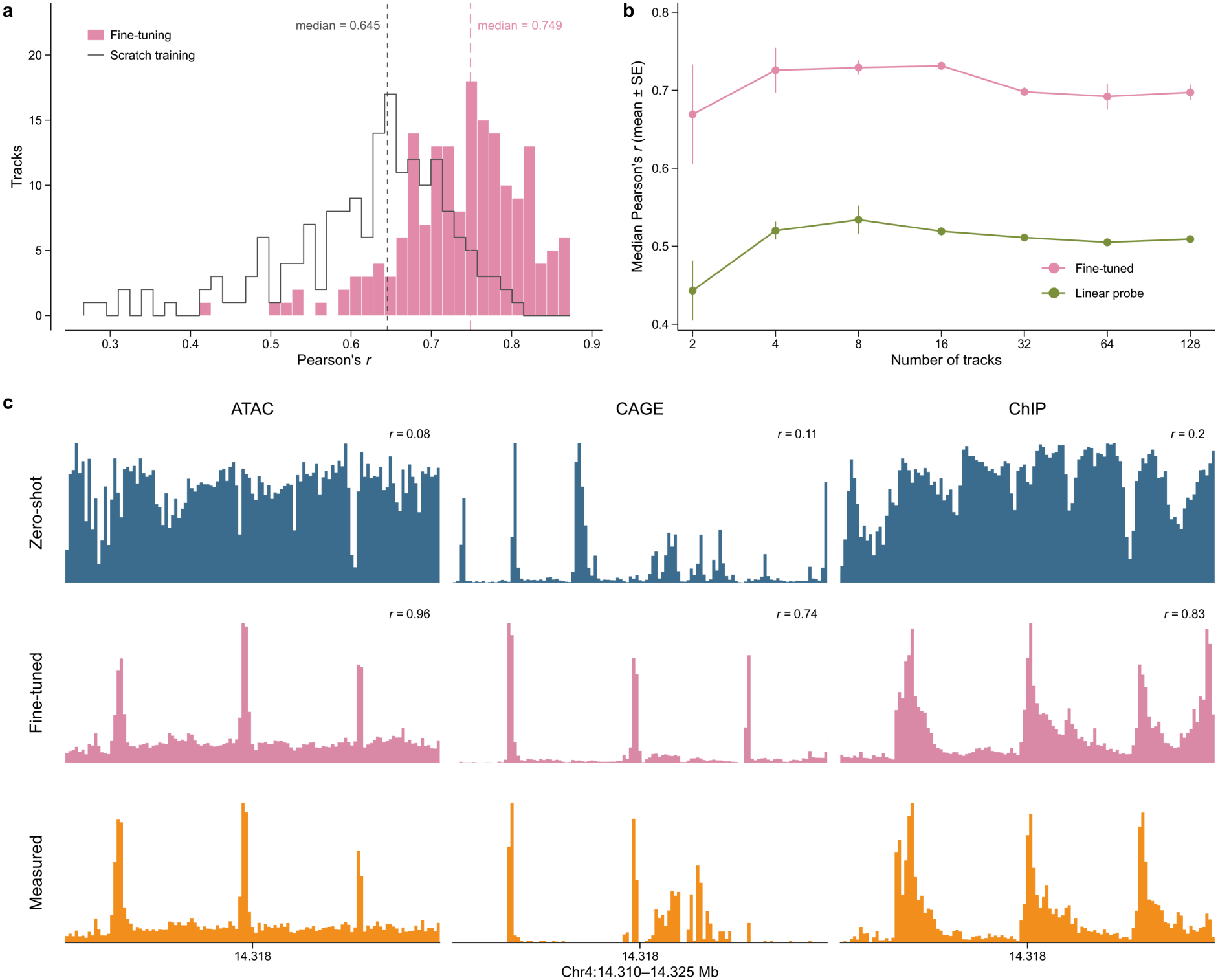
Mammalian gene regulatory information efficiently adapts to *Arabidopsis thaliana*. **a**, Distribution of Pearson correlations between predicted and measured *A. thaliana* regulatory signal across held-out test windows for each of 176 tracks after fine-tuning from mammalian-pretrained weights (pink) or training the same model from random initialization (scratch training; gray outline). Vertical dashed lines indicate the median Pearson’s *r* across tracks for each model. **b**, Predictive performance after fine-tuning the full mammalian-pretrained model (pink) or training a linear probe while keeping the pretrained representation frozen (green) using subsets of 2–128 *A. thaliana* regulatory tracks. Points show the mean median Pearson’s *r* across replicate subset selections (*n*=3), and error bars indicate s.e.m. **c**, Representative ATAC-seq, CAGE-seq, and ChIP-seq predictions across a held-out test window on chromosome 4 (14.310– 14.325 Mb). For each assay, the best-matched mammalian zero-shot prediction (blue) is shown above the corresponding fine-tuned prediction (pink) and measured *A. thaliana* signal (orange). Pearson’s *r* values indicate correlation between predicted and measured signal within the displayed genomic window and do not represent genome-wide track performance.

**Fig. 3:**
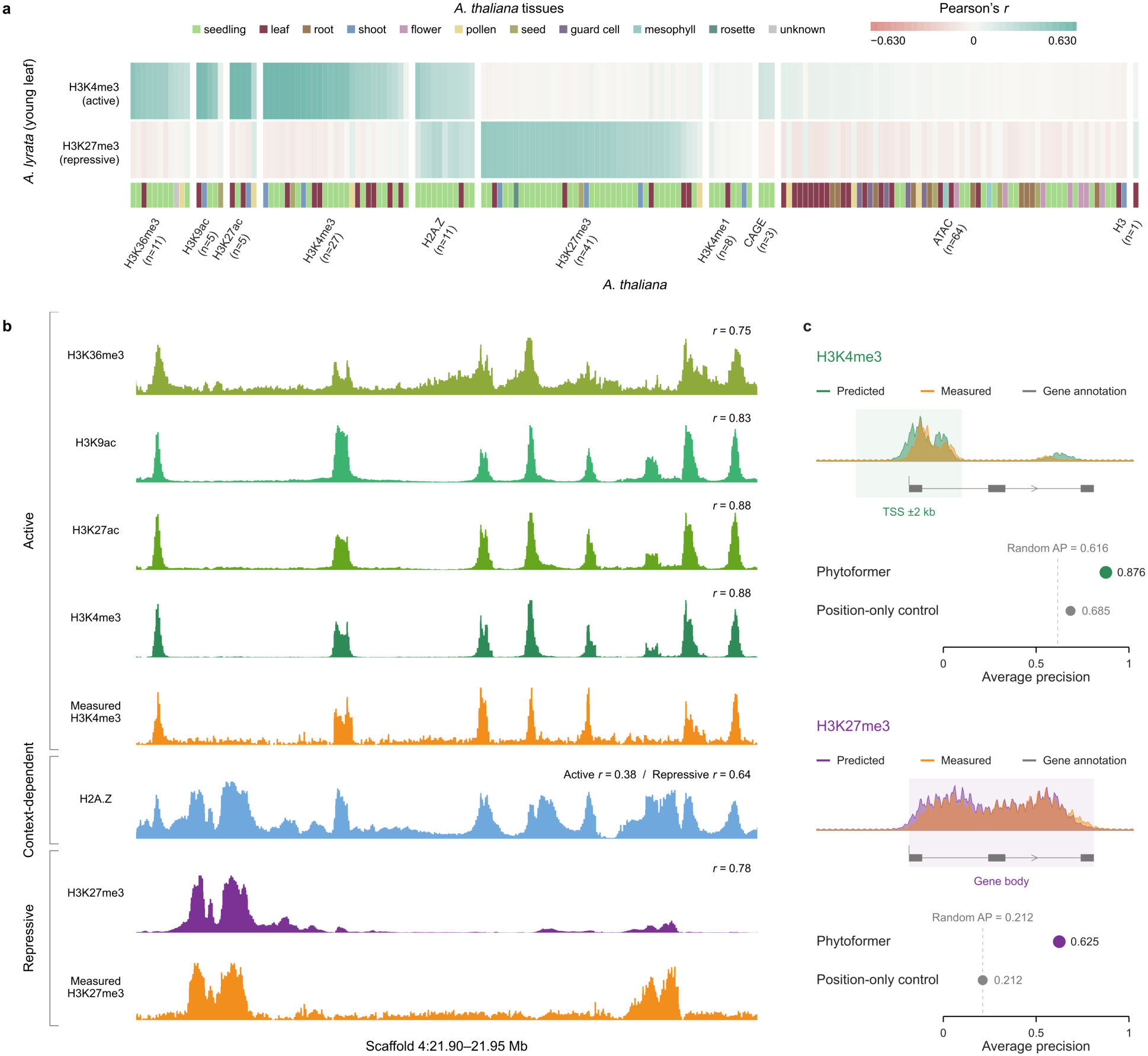
*Arabidopsis thaliana* gene regulatory information transfers to *Arabidopsis lyrata* zero-shot. **a**, Heatmap of Pearson’s *r* between zero-shot predictions from the *A. thaliana*-fine-tuned model and experimentally observed *A. lyrata* H3K4me3 (top) or H3K27me3 (bottom) profiles. Each column represents one predicted *A. thaliana* regulatory output track, grouped by assay type or histone modification. Heatmap colors indicate the strength and direction of correlation, with red representing negative correlations, teal representing positive correlations and white indicating *r* = 0. The colored annotation strip below the heatmap indicates the tissue of origin for each *A. thaliana* track, with grey denoting unknown tissue identity. Sample sizes (*n*) are shown below each track group. **b,** Representative *A. lyrata* genomic region showing zero-shot predictions from selected active, context-dependent and repressive chromatin output tracks together with experimentally observed H3K4me3 and H3K27me3 profiles. Pearson’s *r* values indicate correlation across the displayed window with observed H3K4me3 for the active-mark predictions and with observed H3K27me3 for the H3K27me3 prediction. For H2A.Z, correlations with both observed H3K4me3 (Active) and H3K27me3 (Repressive) are shown. **c,** Annotation-aware evaluation of zero-shot chromatin-feature predictions in *A. lyrata*. H3K4me3 was evaluated within transcription start site (TSS) ±2-kb windows (top; *n* = 29,994), and H3K27me3 across annotated gene bodies (bottom; *n* = 29,987). Schematics are conceptual illustrations of the evaluation regions, not measured loci, showing predicted and measured signals within the corresponding genome regions. Average precision (AP) was calculated by ranking regions according to predicted signal and compared with genomic position-only controls based on TSS proximity (H3K4me3) or gene-body membership (H3K27me3). Points represent mean AP across 15 H3K4me3 and 28 H3K27me3 BioProjects, respectively, with multiple *A. thaliana* tracks from the same BioProject averaged before calculating the overall mean. Grey dashed lines indicate random expectation, corresponding to the prevalence of experimentally marked regions.

To illustrate varying degrees of cross-kingdom regulatory correspondence at an individual locus, we selected a single 25-kb genomic interval in which zero-shot predictions from a human DNase-seq track exhibited strong agreement with H2A.Z (*r* = 0.84), intermediate agreement with accessibility (*r* = 0.53), and little agreement with H3K9ac (*r* = 0.04) (Fig. 1d). Together, these results show that a mammalian-trained regulatory model retains sequence-associated information predictive of multiple classes of plant regulatory activity despite deep evolutionary divergence.

### Fine-tuning recovers plant regulatory patterns from mammalian representations

After demonstrating that mammalian regulatory information transfers modestly to *A. thaliana*, we next tested whether this information could provide a foundation for learning plant-specific regulatory activity. We replaced the mammalian output heads with an *A. thaliana* head and continued training the entire mammalian-pretrained model on 176 *A. thaliana* regulatory tracks (fine-tuning; Extended Data Fig. 1). Across 46 held-out genomic windows, fine-tuning increased the median Pearson correlation from *r* = 0.196 for the best-matched mammalian zero-shot predictions to *r* = 0.749 (range = 0.422–0.870), corresponding to a median within-track improvement of Δ*r* = 0.541 (Fig. 2a). High predictive performance was observed across assay classes, with median correlations of *r* = 0.726 for ATAC-seq, 0.767 for ChIP-seq and 0.599 for CAGE-seq. However, the CAGE-seq estimate was based on only three tracks, compared with 64 ATAC-seq and 109 ChIP-seq tracks.

To determine whether mammalian pretraining improved learning beyond that achievable from the available plant data alone, we trained the Enformer architecture from random initialization with only our 176 *A. thaliana* tracks. Although this ‘from scratch’ model learned substantial regulatory signal (mean Pearson’s *r*=0.623; median=0.645), mammalian initialization followed by fine-tuning increased performance to a mean *r* of 0.737 (median=0.749; mean Δ*r*=0.115), with alternate-seed runs yielding medians of 0.741 and 0.703. Fine-tuning from mammalian weights improved Pearson correlation for all 176 tracks, including mean gains of 0.102 across ATAC-seq and 0.124 across ChIP-seq datasets (Extended Data Fig. 5).

### Minimal plant data are sufficient to adapt mammalian regulatory representations

We next tested how much plant-specific data was required for fine tuning. Models were fine-tuned using progressively larger subsets containing equal numbers of ATAC-seq and ChIP-seq tracks, ranging from one track of each assay to 64 tracks of each, with three independently sampled subsets evaluated at each dataset size (Fig. 2b). Fine-tuning on only one ATAC-seq and one ChIP-seq track achieved a mean replicate median Pearson correlation of *r*=0.669 ± 0.064 s.e. Performance increased rapidly to *r*=0.726 ± 0.029 with four total tracks and *r*=0.729 ± 0.009 with eight tracks, reaching a maximum of *r*=0.731 ± 0.004 with 16 tracks. Increasing the number of training tracks beyond this point produced no further improvement in average predictive performance while using fixed hyperparameters, with correlations remaining approximately 0.69–0.70 for subsets containing 32–128 tracks.

To determine whether this improvement required adaptation of the pretrained sequence representations themselves, we compared full fine-tuning with a less intensive linear probe^22^ method where mammalian trunk remained frozen and only the corresponding plant prediction head was trained (Extended Data Fig. 1). The linear probe retained substantial predictive information, achieving *r*=0.443 ± 0.038 with two tracks and *r*=0.534 ± 0.018 with eight tracks. However, full fine-tuning outperformed the linear probe at every dataset size, with an advantage of approximately Δ*r*=0.19–0.23 across the subset series (Fig. 2b). Mammalian pretraining therefore provides predictions that are already informative in plants, but fine tuning those representations substantially improves their ability to predict specific plant regulatory data.

Genome-wide improvements were also apparent at individual held-out loci (Fig. 2c). At the representative region shown, local correlations increased from *r*=0.08 to 0.96 for ATAC-seq, from *r*=0.11 to 0.74 for CAGE and from *r*=0.20 to 0.83 for ChIP-seq following fine-tuning. Fine-tuned predictions reproduced most of the measured regulation and transcription signal across all three assay types, whereas the corresponding mammalian zero-shot predictions showed substantially weaker agreement. Overall, these results indicate that fundamental features of cis-regulatory sequence organization are sufficiently conserved across kingdoms to remain at least partially informative, providing a strong foundation for plant regulatory prediction that can be adapted with relatively limited plant-specific supervision.

### Cross-species transfer from Arabidopsis thaliana to Arabidopsis lyrata

To test whether plant-adapted regulatory representations generalize beyond the species used for fine-tuning, we applied the *A. thaliana*-fine-tuned model zero-shot to the *A. lyrata* ‘MN47’ genome^23^ and evaluated predictions against two publicly available H3K4me3 and H3K27me3 ChIP–seq datasets.

Cross-species zero-shot predictions were organized by broad chromatin state rather than exact assay identity. Against the measured *A. lyrata* H3K4me3 (active chromatin) profile, active chromatin associated ChIP-seq tracks from *A. thaliana* (H3K27ac, H3K9ac, and H3K36me3) predictions achieved median Pearson’s *r* values of 0.612, 0.489, and 0.414, respectively, compared with *r* = 0.539 for matching H3K4me3 predictions (Fig. 3a). Overall, 23 of the 176 *A. thaliana* outputs exceeded *r* = 0.5 against measured H3K4me3. Measured *A. lyrata* H3K27me3 (repressive chromatin) was likewise best recovered by corresponding *A. thaliana* H3K27me3 predictions (median *r* = 0.396), whereas active-mark predictions were generally weakly or negatively correlated (Fig. 3a). H2A.Z predictions correlated with both measured H3K4me3 and H3K27me3 (median *r* = 0.281 and 0.246, respectively), a pattern also observed after fine-tuning on individual *A. thaliana* H2A.Z tracks (Extended Data Fig. 6). High cross-species correlations were not restricted to datasets sharing the same annotated tissue label (Fig. 3a).

At a representative locus, active-mark predictions recovered regions of elevated H3K4me3 measured signal (window-specific *r* = 0.75–0.88), H3K27me3 predictions recovered broad repressive domains (*r* = 0.78), and H2A.Z predictions correlated with both observed H3K4me3 (*r* = 0.38) and H3K27me3 (*r* = 0.64; Fig. 3b).

Finally, to evaluate whether cross-species signal transfer could support *in silico* chromatin annotation, we examined *A. thaliana* zero-shot predictions in gene-associated regions of *A. lyrata*, focusing on active H3K4me3 near transcription start sites (TSS ±2 kb) and repressive H3K27me3 across gene bodies. Predicted and experimentally measured signals showed concordance across genomic bins within these annotated regions, with Pearson *r* = 0.650 and Spearman *ρ* = 0.459 for H3K4me3, and *r* = 0.597 and *ρ* = 0.429 for H3K27me3. We next used MACS3^24^ to identify experimental ChIP-seq peaks supported across replicates and evaluated whether mean predicted signal could distinguish genomic regions containing these peaks from regions without them. Predictions achieved average precision (AP) values of 0.876 for H3K4me3 across TSS windows and 0.625 for H3K27me3 across gene bodies, exceeding their respective position-only controls (0.685 and 0.212; Fig. 3c). Together, these results extend zero-shot signal correspondence to a gene-associated annotation task, demonstrating that chromatin-state associations learned in *A. thaliana* can support prioritization of experimentally marked regions in an untrained plant species.

## Discussion

Deep learning has emerged as a powerful approach for learning regulatory information directly from genomic sequences. Although public plant regulatory genomic datasets are increasing in availability^3–5^, extensively characterized mammalian systems such as human and mouse provide far greater depth and diversity of regulatory datasets^10,11^, creating an opportunity to ask whether information learned from these resources can be applied across large evolutionary distances. More broadly, predictive genomics is increasingly moving toward shared frameworks and knowledge transfer across human, other animal, and plant systems^25^. Recent multi-kingdom models have further demonstrated that regulatory representations can be learned by jointly training across animal and plant functional genomic data^26^. Previous studies demonstrated cross-species transfer of regulatory sequence models within animals^27,28^ and within plants^9,29–31^, but animal-to-plant zero-shot prediction remained largely unexplored. Through a series of zero-shot and fine-tuning experiments, we show that mammalian regulatory models retain detectable predictive information in plants, that mammalian pretraining improves plant prediction relative to learning the same task from scratch, and that much of this benefit can be realized with limited plant training data. Once adapted in *Arabidopsis thaliana*, the model further transfers regulatory information zero-shot to *Arabidopsis lyrata* across biologically related but distinct chromatin features and tissue contexts, highlighting its potential to infer regulatory landscapes in related species with limited functional genomics resources.

Although most zero-shot correlations in our work were weak, a subset of mammalian predictions showed stronger agreement with plant regulatory profiles than shuffled controls, particularly for active histone modifications and H2A.Z. This structured transfer is consistent with previous evidence that plants and animals share fundamental aspects of chromatin organization, including sequence-associated nucleosome positioning^20^ and H2A.Z enrichment at promoter-proximal nucleosomes^32^. However, whether these associations reflect conserved regulatory motifs, broader sequence-encoded features of chromatin organization, or another mechanism remains unresolved.

Mammalian pretraining also improved adaptation to plant genomes, even with limited regulatory data. Consistent with previous studies demonstrating the benefits of genomic model pretraining^33–35^, linear probing recovered predictive information from frozen mammalian representations, while full fine-tuning outperformed training from scratch in *A. thaliana*. Notably, fine-tuning on just two plant regulatory tracks (one ATAC-seq and one ChIP-seq) approached the performance achieved with substantially larger training sets. These findings suggest that mammalian regulatory pretraining could reduce the functional-genomics data requirements for predictive modeling in understudied plant species, although whether comparable data efficiency extends to other plant species and regulatory assays remains to be tested.

Following adaptation to *A. thaliana*, the model generalized to *A. lyrata* without additional training, extending previous demonstrations of cross-species regulatory prediction in plants^30,36,37^. Predictive associations were observed even across distinct assays or tissue contexts. Active histone marks showed substantial cross-assay correspondence, while H2A.Z predictions captured both active and repressive chromatin patterns, including spatially distinct regions at individual loci. These findings are consistent with the context-dependent regulatory associations of H2A.Z in plants^38,39^, as well as existing evidence that aspects of plant regulatory sequence are often broadly conserved^40^, despite extensive sequence turnover in some cases^41^. Importantly, this cross-species correspondence extended to a gene-associated annotation task, where zero-shot predictions distinguished regions containing experimentally supported H3K4me3 and H3K27me3 peaks from those without detected peaks, outperforming controls based on genomic position alone. This improvement supports the use of transferred predictions to prioritize candidate chromatin-marked regions in species lacking corresponding experimental datasets. Although precise peak localization and regulatory function remain to be established, these findings provide a foundation for sequence-based *in silico* chromatin annotation.

The transferability of regulatory information across great evolutionary distances raises questions about which sequence-encoded regulatory features are shared across lineages and which are lineage-specific. Future work integrating sequence attribution, *in silico* perturbation analyses and experimental validation could identify the sequence features underlying this transfer and establish their regulatory roles. Extending this framework to more divergent plant lineages, complex crop genomes, and diverse developmental and environmental contexts could help establish the evolutionary and biological limits of regulatory information transfer. As genome sequencing continues to outpace functional genomic profiling, transferable gene regulatory knowledge from a phylogenetically diverse subset of well-characterized species may ultimately enable the imputation of regulatory landscapes across the tree of life without requiring comprehensive experimental characterization of every species.

## Methods

### Standardized prediction workflow

Unless otherwise noted, methods were adapted from Johnson, 2026^42^. We developed Phytoformer, a species-agnostic, containerized workflow for processing functional genomics data and training and evaluating Enformer^12^ models, with support for AI agent-assisted execution (Extended Data Fig. 1). The workflow automates pre-processing through retrieval of genome assemblies and sequencing data from NCBI, quality control, read alignment, and generation of regulatory signal tracks in BigWig format. Technical replicates are grouped and averaged, and the resulting signal tracks are processed into model-ready tensors and partitioned into non-overlapping training, validation and test sets. Users can zero-shot with the base Enformer human model or our *Arabidopsis thaliana* fine-tuned model into any species, or fine-tune with a new species.

### Metadata curation

All datasets used in this study are publicly available through NCBI Sequence Read Archive (SRA)^43^ and Gene Expression Omnibus (GEO)^44^. *A. thaliana* metadata were queried using Entrez (v23.9)^45^ with the search terms “Arabidopsis thaliana”, “ATAC-Seq”, “ChIP-Seq”, and “CAGE-Seq”. Additional sample-level metadata, including genotype, tissue type, and growth protocol information, were retrieved using GEOquery (v2.78.0) in R (v4.5) ^46^.

To attempt exact matching of functional genomic datasets with the TAIR10 reference genome^21^, *A. thaliana* datasets were generally restricted to wild-type ‘Columbia-0’ samples. Rows were retained if case-insensitive matches to “Columbia-0”, “Col-0”, “wild-type”, “WT”, or similar variants were present in the metadata columns “ecotype”, “genotype”, “background”, “cultivar”, “strain”, or “variation”. Library metadata fields (“LibraryStrategy”, “LibrarySelection”, and “LibraryLayout”) were used to retain paired-end ATAC-seq, paired-end ChIP-seq, and single-end CAGE-seq datasets. Entries containing the terms “input”, “mutant”, “transgene”, “chloroplast”, or “mitochondria” were excluded. However, some retained datasets are from mutant lines (Supplementary Table 1). ChIP-seq datasets were further restricted to a curated set of regulatory factors and histone modifications. Experiments containing case-insensitive matches to “MYC2”, “H3K27ac”, “H3K4me3”, “H3K36me3”, “CTCF”, “H3K27me3”, “H3K4me1”, “H3K79me2”, “H2AZ”, or “H3K9ac” were retained. Best efforts were made to apply these filtering criteria consistently across datasets.

Track labels were generated programmatically by extracting descriptive terms from concatenated metadata fields, including growth protocol descriptions, followed by removal of common filler words. After automated grouping of technical replicates, the resulting metadata table was manually inspected. Ungrouped replicates were assigned group identifiers where appropriate, and samples with ambiguous or insufficient metadata were excluded. Grouped technical replicates were averaged into a single signal file. In the end, 109 ChIP-, 64 ATAC-, and 3 CAGE-seq datasets were retained in the final *A. thaliana* curated dataset, as documented in the output targets file (Supplementary Table 1). The same filtering strategy was applied to *Arabidopsis lyrata* accession ‘MN47’ datasets, substituting “Arabidopsis thaliana” and “Columbia-0”, along with their derivatives, with “Arabidopsis lyrata” and “MN47”, respectively (Supplementary Table 2). Metadata included is not exhaustive, focused on capturing assay type, tissue type, age, and growth conditions. Information was restricted to what could be reasonably discerned from the publications, SRR ID metadata, and sample names.

### Data preprocessing

Using the curated metadata, raw FASTQ files were downloaded with SRA Toolkit (v3.2.1)^43^. Reads were trimmed and quality-controlled using fastp (v1.0.1)^47^. Trimmed reads were aligned to the TAIR10 reference genome (GCF_000001735.4) using bwa-mem2 (v2.2.1)^48^ with the -h 16 parameter to retain up to 16 high-scoring alternative alignments per read^49^.

Alignments were sorted, deduplicated, and indexed using SamTools (v1.18)^50^. Deduplicated BAM files were converted to BigWig format using Basenji’s bam_cov.py, which resolves multi-mapped reads using an expectation-maximization algorithm, corrects for GC bias, and smooths signal across genomic positions using a Gaussian filter^49^. Coverage generation used bam_cov.py with -m 10 -s 32 -g and the corresponding reference FASTA.

Technical replicate BigWig files were averaged to produce a single signal track per experiment. Experiments lacking replicates were excluded from downstream analyses. BigWig files and corresponding targets.txt files were processed using basenji_data.py^14^ using 128-bp sums, scale=1, and assay-specific soft-clipping thresholds of 256 for ATAC-seq, 64 for CAGE-seq and 608 for ChIP-seq to generate TensorFlow Record (TFRecord) files^49^. Soft-clipping thresholds were estimated from the upper tails of nonzero training-bin signal distributions, using the upper quartile plus three interquartile ranges after log transformation, and summarized by the median within each assay. Signals exceeding these thresholds were compressed using a square-root transformation. TAIR10 assembly gaps were excluded using a reference-specific BED file.

Each 196,608-bp genomic input window provided sequence context for regulatory predictions across the central 114,688 bp (896 bins of 128 bp). Windows were initially partitioned into training (80%), validation (10%), and test (10%) sets, then filtered to eliminate overlap between input windows across partitions, prioritizing test over validation and validation over training. The final dataset comprised 473 training, 46 validation, and 46 held-out test windows.

### Zero-shot

All Enformer work was completed using lucidrains’ enformer-pytorch adaptation of Enformer (https://github.com/lucidrains/enformer-pytorch; containerized in Data Accessibility). We initialized Enformer using the jointly trained human–mouse trunk weights (EleutherAI/enformer-official-rough, revision affe5713ae9017460706a44108289b13c5fee16c) and used the original human head for mammal-to-plant zero-shot inference and an *A. thaliana*-specific head configured for 176 target tracks for full fine-tuning^12^. The plant head used HeadAdapterWrapper with post_transformer_embed=False and a Softplus output activation; all trunk parameters were optimized during full fine-tuning.

Input sequences consisted of 196,608 bp genomic windows encoded on-the-fly from gzip-compressed TFRecords as one-hot A/C/G/T representations, with ambiguous bases encoded as all-zero A/C/G/T rows. Targets were loaded as per-bin signal values corresponding to 128 bp resolution bins.

Zero-shot predictions were generated for all 5,313 human Enformer outputs across 46 held-out *A. thaliana* test windows, comprising 41,216 pooled 128-bp output bins. Pearson correlations were calculated between each human output and the 176 *A. thaliana* regulatory tracks, with the highest-correlated human output selected for each plant track. As a shuffled control, complete target windows were randomly reassigned using a single derangement shared across all tracks, preserving within-window bin order. Best-matching human outputs were independently selected for the observed and shuffled datasets using the same procedure. Human-head inference was performed using BF16 precision without reverse-complement test-time averaging.

### Fine-tuning

For fine-tuning, models were optimized using Poisson negative log-likelihood loss (log_input=False, full=True). Seeds 41, 42 (model used for analysis), and 43 were tested. Optimization was performed using Adam (learning rate 2×10^-4^; β=(0.9, 0.999); ε=1×10^-8^) with gradient clipping (max norm 0.2)^51^. FP16 autocast with gradient scaling was used, with loss calculated in FP32. Gradient accumulation was used with a micro-batch size of 2 and 8 accumulation steps, yielding a nominal effective batch size of 16, with the final partial accumulation group retained and rescaled.

A 625-optimizer-step warm-up schedule preceded adaptive learning rate decay via ReduceLROnPlateau (factor 0.5, patience 2, minimum learning rate 1×10^-6^). Full 176-track models were trained for up to 100 epochs with early stopping (patience 8; minimum improvement threshold 1×10^-3^), and a checkpoint was saved when validation loss improved over the saved best by more than 1×10^-3^. The reference seed-42 checkpoint was selected at epoch 66, and training stopped at epoch 74. Reverse-complement augmentation was applied with 50% probability during training. Positional jitter of ±3 bp was applied to input sequences. Training and any other GPU-related work were performed on a single NVIDIA H200 GPU under SLURM with 300 GB host RAM and 20 CPU threads.

For the scratch control, the entire model was randomly initialized with seed 42 and trained on the same frozen 176-track dataset. Learning rates of 2×10^-4^ and 1×10^-4^ were compared using validation loss; the selected 1×10^-4^ run had a 150-epoch ceiling, its checkpoint was selected at epoch 72, and training stopped at epoch 80. The reported scratch comparison pairs this run with the reference seed-42 fine-tuned model.

Assays were grouped into broad regulatory categories based on established biological function, including accessibility-associated assays (ATAC-seq and DNase-seq), active promoter-associated histone marks (e.g., H3K4me3 and H3K27ac), repressive histone marks (e.g., H3K27me3), transcription-associated assays (CAGE), and TF/cofactor ChIP datasets. For each replicate, eligible tracks were randomly ordered using a prespecified seed. Training subsets were constructed as nested prefixes of this ordering, such that each larger subset retained all tracks from the preceding subset. This design models cumulative acquisition of regulatory datasets and enables paired comparison of performance as additional tracks are introduced. Independent random orderings were generated for each replicate.

For the category-level comparison in Fig. 1c, the total-H3 track was excluded, leaving 175 tracks assigned to five classes. Class separation was quantified as the sum of squared differences between class-specific and overall median correlations, weighted by class size. Statistical significance was assessed using 100,000 permutations of class labels, with a plus-one correction for the empirical *P* value. Because related regulatory tracks are not independent biological replicates, this test was interpreted as a descriptive comparison of class separation.

For Extended Data Figs. 2–4, plant and human regulatory tracks were assigned to six and 12 classes, respectively, based on assay and target metadata, with H2A.Z and H3.3 treated separately. For each plant target, the maximum correlation within each human output class was selected, and class-level summaries were calculated as medians across plant targets. Null-adjusted summaries used the median of paired observed-minus-shuffled correlations. To account for unequal numbers of human outputs across classes, balanced analyses randomly sampled 16 outputs per class across 1,000 iterations, using identical candidate selections for observed and shuffled correlations and across plant targets. Plotted values represent means across iterations, with 2.5th–97.5th percentile ranges reflecting variability in candidate selection rather than genomic sampling uncertainty. Unbalanced analyses included all 176 plant targets, whereas balanced class comparisons included 175 classified targets.

### Fine-tuned in-domain evaluation

Fine-tuned models were evaluated on held-out test TensorFlow Records (TFRecords). Models were set to evaluation mode with gradients disabled. Inference used mixed precision and TF32 acceleration where available. Canonical full-model and scratch evaluations used BF16 forward and reverse-complement inference, reversing reverse-complement output-bin positions before averaging. Per-track correlations pooled all 41,216 output bins across the 46 test windows, with nonfinite pairs excluded and constant inputs reported as undefined. Per-track performance was assessed using Poisson negative log-likelihood, mean squared error, and Pearson correlation coefficient. Spearman correlation used the complete pooled test arrays. Summary statistics and per-track metrics were written to CSV files for downstream analysis. Means and medians summarized per-track metrics; cross-species populations and statistics are described separately below. Local profiles in Figs. 1d and 2c are selected illustrations, with correlations restricted to the displayed intervals.

### Training set size experiments

To assess the effect of training track count on predictive accuracy, subsets of ATAC-seq and ChIP-seq tracks were randomly sampled in equal proportions (1:1, 2:2, 4:4, 8:8, 16:16, 32:32, and 64:64). Three random selection orderings generated nested subsets across track counts. Subset target identifiers selected channels from the same frozen 176-track TFRecords; target tensors were not regenerated. Subset models were fine-tuned using BF16, Adam with learning rate 1×10^-4^, a 625-step warm-up and a 100-epoch ceiling, with micro-batch size 2, eight accumulation steps, gradient norm clipping at 0.2, and the reverse-complement and jitter augmentations described above. CAGE-seq tracks were excluded from these subset experiments due to limited sample size (n=3). Linear-probe models^22^, in which the Enformer trunk was frozen and only the output head was trained, used the same data splits and selected targets, but optimized a Linear (3072,T) plus Softplus head on frozen mammalian features in FP32 using AdamW (learning rate 1×10^-3^, weight decay 1×10^-4^), batch size 2, gradient clipping at 1 and no scheduler. Probe validation was performed every 500 steps up to a 120,000-step ceiling, retaining the minimum finite validation loss under a protocol fixed before test evaluation. Each plotted point is the mean of three subset-specific median test correlations; s.e.m. is their sample standard deviation divided by √3 and reflects subset selection, not biological uncertainty.

### Cross-species evaluation

The *Arabidopsis lyrata* ‘MN47’ reference genome was obtained from Phytozome (ID: 384)^23^, and experimental H3K4me3 and H3K27me3 ChIP-seq datasets were obtained from GEO (GSE54727; SRR1162929–SRR1162932). Only scaffolds ≥196,608 bp (14 retained scaffolds in the reference FASTA dictionary) were retained to accommodate the Enformer input window. The four *A. lyrata* libraries were processed into two replicate-averaged mark tracks using the alignment and coverage workflow described above. Recipient targets used 128-bp sums and scale=1, with a soft-clipping threshold of 192 derived from the recipient training partition, rather than the donor ChIP-seq threshold of 608. Unlike the paired-end *A. thaliana* ChIP-seq datasets, the available *A. lyrata* libraries were single-end. These datasets provided two assay tracks also represented among the *A. thaliana* outputs.

For zero-shot evaluation, the *A. thaliana*-fine-tuned Phytoformer model was applied directly to *A. lyrata* genomic sequences without additional training or fine-tuning. Predictions from all 176 *A. thaliana* regulatory output tracks were compared with experimentally measured *A. lyrata* H3K4me3 and H3K27me3 profiles using genome-wide Pearson correlation to assess cross-species transfer of regulatory features. Correlations were also calculated across the representative genomic region shown in Fig. 3b. Genome-wide correlations were calculated across 1,546,078 paired 128-bp bins spanning 14 *A. lyrata* scaffolds (Fig. 3a). The representative genomic interval in Fig. 3b spans scaffold 4:21.90–21.95 Mb, with 128-bp signals resampled for visualization. No *A. lyrata* measurements were used for model training or fine-tuning; however, recipient measurements informed aspects of preprocessing and retrospective evaluation design. Fig. 3a,b retain the original prediction grid, whereas Fig. 3c uses predictions with corrected terminal-window alignment to the 128-bp grid.

For Extended Data Fig. 6, three separate single-track H2A.Z models were initialized from the original mammalian weights and fine-tuned on SRR11680167_avg2, SRR31537811_avg2 and SRR22306265_avg2, respectively. All used seed 42 and BF16, with the frozen *A. thaliana* partition; selected checkpoints were at epochs 25, 13 and 23, respectively. Zero-shot cross-feature correlations with the two measured *A. lyrata* marks used 76,958 common complete 128-bp bins from 95 recipient test windows and were paired with the corresponding full-model outputs. These are separate dataset adaptations, not three training-seed replicates or validation against measured *A. lyrata* H2A.Z. For enrichment, high measured mark signal comprised the upper 10% of processed bins, including threshold ties and excluding zeros; high predicted H2A.Z used the upper 10%. The high-prediction prevalence in each mark category was divided by that in a neither-mark background standardized within chromosome, TSS-distance strata (500, 1,000, 2,000, 5,000 and 10,000-bp edges) and GC strata (0.30, 0.35, 0.40, 0.45 and 0.50 edges), retaining shared support. Bounds were 95% percentile intervals from 200 within-chromosome block-bootstrap draws using 1,000,064-bp blocks and seed 42, recalculating matching with the original thresholds fixed.

### Annotation-aware evaluation of cross-species chromatin predictions

To assess whether zero-shot predictions prioritized experimentally marked gene-associated regions in *A. lyrata*, we evaluated H3K4me3 within transcription start site (TSS) ±2-kb windows and H3K27me3 across annotated gene bodies. We retained 17 H3K4me3 and 32 H3K27me3 *A. thaliana* output tracks from 15 and 28 BioProjects, respectively, selected from broadly leaf-compatible vegetative samples, including leaf, rosette and seedling material, with no identified treatment in the retained metadata. Tracks associated with treatments, mutants or ambiguous experimental conditions were excluded, and selection was independent of recipient-species performance. Evaluation was restricted to 1,346,562 eligible 128-bp bins (172.36 Mb) across scaffolds 1–8 with A/C/G/T-only output-bin sequence and finite coverage in all 49 predictions and both experimental mark tracks; zero values remained eligible. Regions were constructed from gene features in the *A. lyrata* v2.1 annotation, using strand-specific gene boundaries to define TSSs and gene bodies. The source was Alyrata_384_v2.1.gene.gff3 paired with the v1 assembly. GFF coordinates were converted to zero-based half-open intervals; TSSs were the gene start on the plus strand and end minus one on the minus strand, with ±2-kb windows clipped to scaffold bounds. Transcript isoforms did not create additional observations, overlapping genes remained separate units, and regions required at least 128 eligible bp.

Experimental labels were derived from *A. lyrata* young-leaf ChIP-seq data (GSE54727). Two IP libraries per mark used the shared input SRR1162935. IP alignments were filtered using MAPQ ≥30 and SAMtools (v1.18; exclusion flag 3844); MACS3 v3.0.1 (-g 200000000)^24^. IP alignments used bwa-mem2 (v2.2.1)/SAMtools; the separately processed input used BWA 0.7.17-r1188/SAMtools. Following MAPQ ≥30 filtering, input-controlled peaks were called independently for each replicate using MACS3 (v3.0.1; --nomodel, -q 0.01; additionally --broad-cutoff 0.1 for H3K27me3)^24^. H3K4me3 and H3K27me3 peaks were called using narrow and broad modes, with 150-bp and 300-bp extensions, respectively. Qualifying replicate peaks were paired one-to-one using ≥50% reciprocal overlap, and their intersections defined concordant peak cores. Regions overlapping ≥128 eligible bp of the union of concordant cores were classified as positive, yielding 18,486 of 29,994 H3K4me3 regions and 6,364 of 29,987 H3K27me3 regions. The 128-bp requirement could be met anywhere within the region by the union of eligible core fragments; no minimum fraction of the region was required. Negative labels indicate absence of qualifying detected support, not demonstrated absence of the mark.

Regions were ranked by their eligible-base-weighted mean predicted signal over the entire eligible region, including bases outside concordant cores and evaluated using average precision (AP). Annotation-only bin scores were defined as negative midpoint distance to the nearest annotated TSS for H3K4me3 and the fraction of each bin covered by annotated gene bodies for H3K27me3. For position-only controls, regional means and maxima were evaluated using identical regions and labels; the higher-performing summary (mean for H3K4me3 and maximum for H3K27me3) was displayed retrospectively. The H3K27me3 control was nearly constant and approximated a prevalence-based null.

Non-interpolated average precision (AP) was calculated as the sum of precision weighted by changes in recall across the complete ranking, with tied scores evaluated together and equal total weight assigned to each annotated region. A custom implementation was independently verified against scikit-learn using matched sample weights. AP values were averaged first within mark-specific BioProjects and then equally across BioProjects. The conventional random-AP reference was the weighted positive-class prevalence, calculated using the corresponding evaluation masks and weights (61.6% for H3K4me3 and 21.2% for H3K27me3).

For annotation-restricted continuous correlations, eligible annotation-overlapping bins were evaluated without duplicate counting. Pearson correlation was weighted by the number of base pairs overlapping the annotation mask, and Spearman correlation was calculated as the weighted Pearson correlation of midranks assigned within that mask. Correlations were averaged first across experiments within each mark-specific BioProject and then equally across BioProjects. These analyses were descriptive; no inferential confidence intervals or significance tests were calculated.

### Plots

Histograms were generated using ggplot2 in R^52^. Figure production also used Python plotting and SVG assembly; the donor-class figures used Matplotlib (v3.10.0)^53^.

### AI usage

Codex (GPT-6.1-Sol high) was used to audit and generate code and to review and edit the manuscript. ChatGPT (GPT-6) was used to audit Codex outputs and revise manuscript text.

## Declarations

### Ethics approval and consent to participate

Not applicable.

### Consent for publication

Not applicable.

### Availability of data and materials

All code and commands used to generate these data are documented and stored on GitHub (https://github.com/Scrumpis/phytoformer v0.2.0) as a reusable pipeline for additional species. Container definitions are provided for Phytoformer, with the Docker images available on DockerHub (pre-processing: https://hub.docker.com/r/scrumpis/basenji-preprocess v0.2.0 and https://hub.docker.com/r/scrumpis/geoquery v0.2.0; zero-shot and fine-tuning: https://hub.docker.com/r/scrumpis/enformer-pytorch v0.2.0) and the Dockerfile available on GitHub. Tracks/targets list text files, TensorFlow record files, and *Arabidopsis thaliana* fine-tuned checkpoints are available on Zenodo (DOI: 10.5281/zenodo.20388787).

### Competing interests

The authors declare that they have no competing interests.

### Funding

This work was funded by a grant issued by BASF (Ludwigshafen, Germany) to N.A.J. and E.L.P. in collaboration with B.M, M.B., and E.I., the Outstanding Scholar Fellowship and Dissertation Completion Fellowship from Michigan State University’s College of Natural Science to N.A.J., as well as the International Weed Genomics Consortium with funding from Foundation for Food and Agriculture Research (FFAR grant number DSnew-0000000024), Bayer AG, Corteva Agriscience, Syngenta Ltd, BASF SE, and CropLife International (Global Herbicide Resistance Action Committee) to N.A.J. and E.L.P.

### Authors’ contributions

N.A.J. conceptualized the initial project, curated datasets, developed computational workflows, performed analyses, generated figures, and wrote the manuscript. N.A.J., M.B., B.P.M., and E.L.P. jointly refined the project design, interpreted results, and shaped the direction of the study. M.B., B.P.M., and E.L.P. jointly supervised the study. All authors contributed to refinement of methods, results, manuscript editing, and approved the final manuscript.

## Acknowledgements

We acknowledge the Institute for Cyber-Enabled Research (ICER) at Michigan State University for providing essential computational resources and services to complete this research through the High-Performance Computing Cluster (HPCC).

---

**Extended Data Fig. 1:**
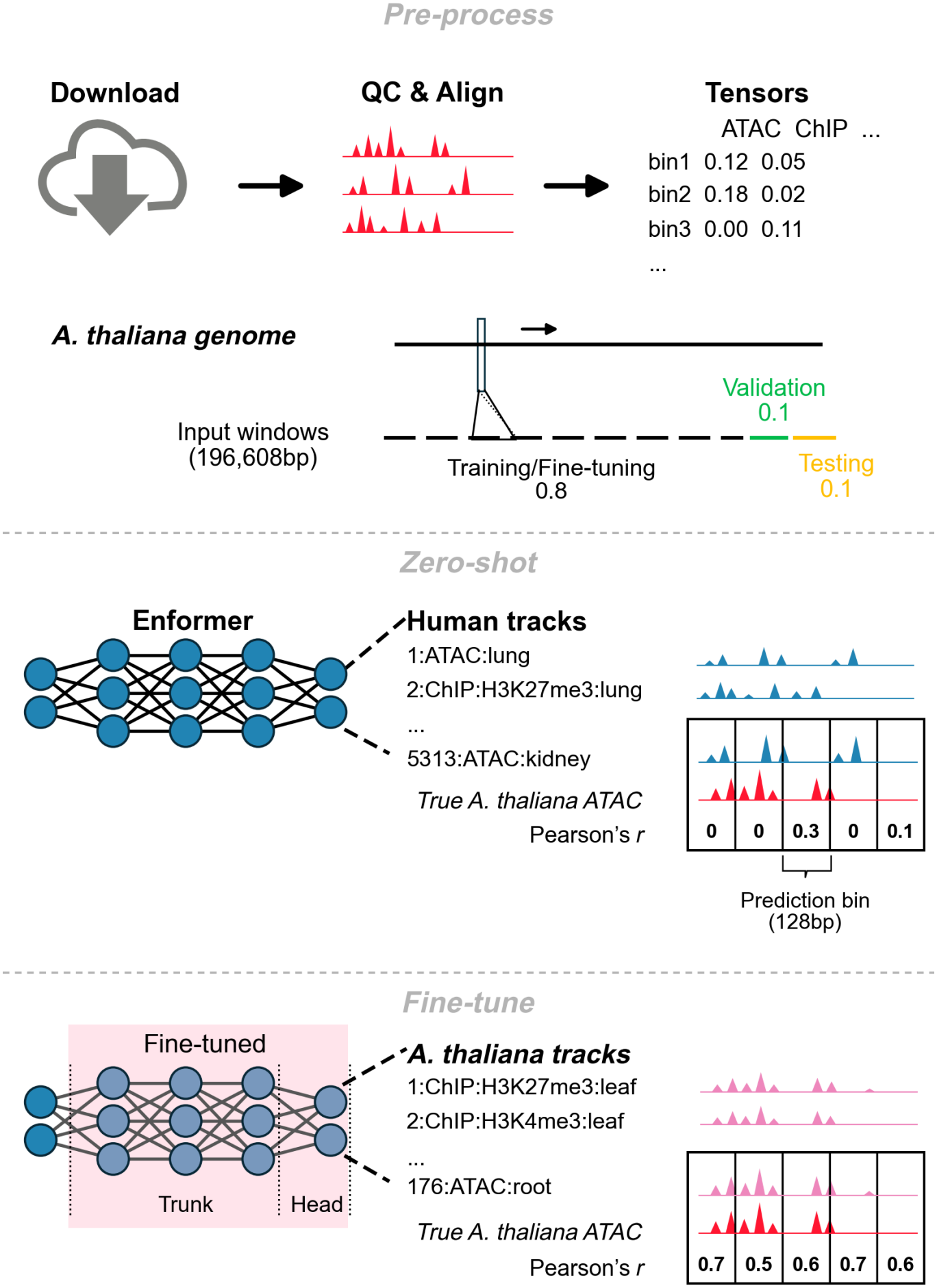
Phytoformer workflow used with *Arabidopsis thaliana*. **Pre-process**, Public data are downloaded through standard NCBI and GEO identifiers (GCA, SRR, etc.). Data are quality controlled (QC) and FASTQs are aligned against their reference genome. Alignments are converted into a numerical matrix representation (tensor) for more efficient usage by Enformer. The input genome is divided into 196,608bp windows, with central 114,688-bp outputs, which are randomly partitioned into training, validation, and testing sets. The diagram shows nominal initial split proportions; full-context overlap filtering retained 473 training, 46 validation and 46 test windows in *A. thaliana*. **Zero-shot**, Genome windows are used as input for Enformer, which predicts binned regulatory signal at each of the datasets/tracks it has been trained with. 128bp binned predicted values are compared to true data from NCBI with Pearson’s *r*. **Fine-tune**, The full Enformer trunk is unfrozen for fine-tuning and kept frozen for linear probing, and the output head is replaced by an *Arabidopsis thaliana* head to further train on *A. thaliana* data. Predictions in held-out genomic windows are compared to true data.

**Extended Data Fig. 2:**
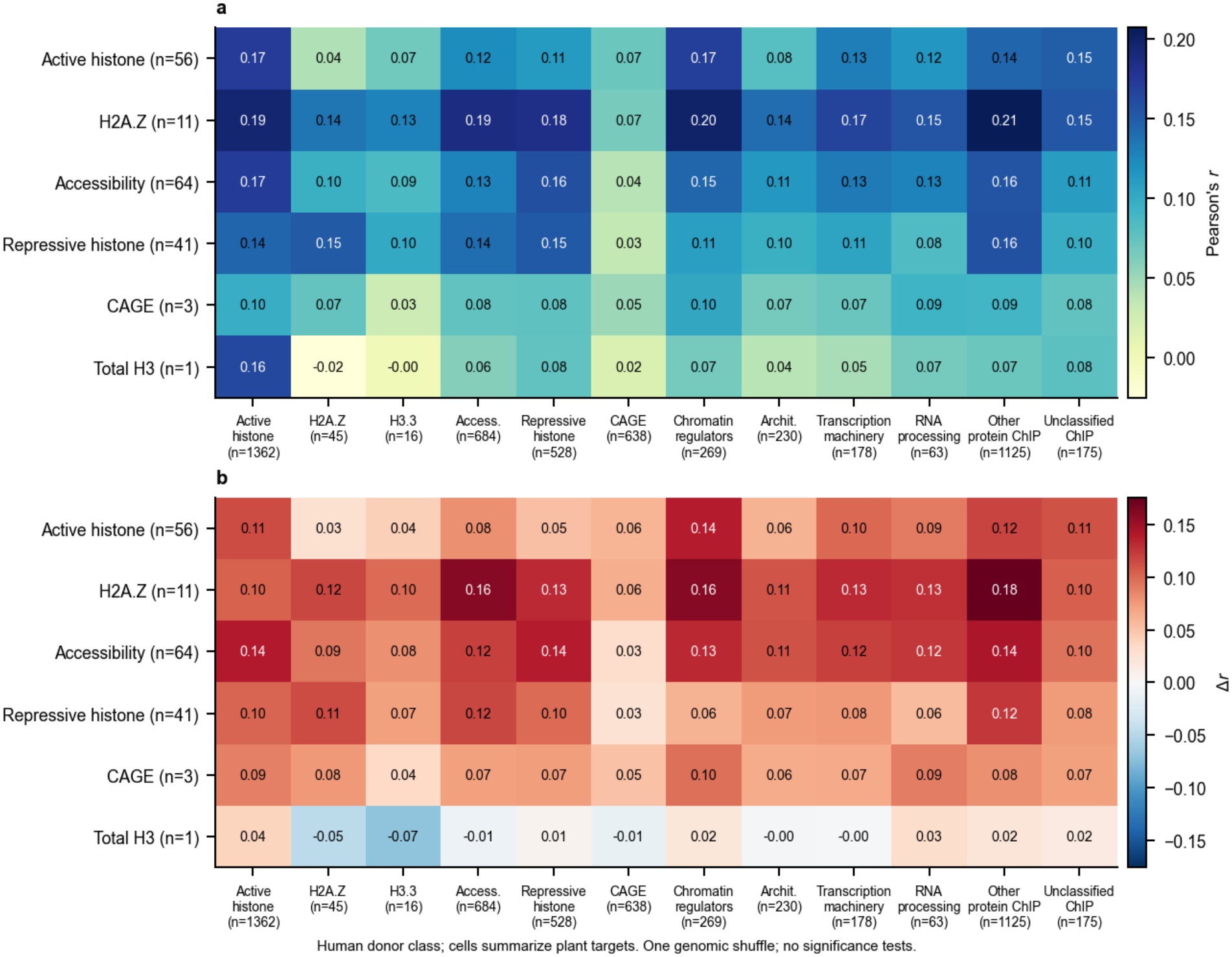
Class-resolved zero-shot correlations between human model outputs and *Arabidopsis thaliana* regulatory profiles. **a**, Heatmap showing zero-shot Pearson correlations (*r*) between human Enformer outputs and experimentally measured *A. thaliana* regulatory profiles across held-out genomic regions. For each plant target, the maximum correlation among human outputs (donor) within each donor class was identified, and values were summarized across plant targets within each regulatory class. **b**, Corresponding excess correlation relative to a genomic-shuffled control, calculated as the paired difference (Δ*r*) between observed and shuffled within-class maximum correlations for each plant target before aggregation. Rows represent *A. thaliana* regulatory feature classes, and columns represent human model output classes. Sample sizes (*n*) indicate the number of plant targets and human outputs. One genomic shuffle was used, and no statistical significance tests were performed.

**Extended Data Fig. 3:**
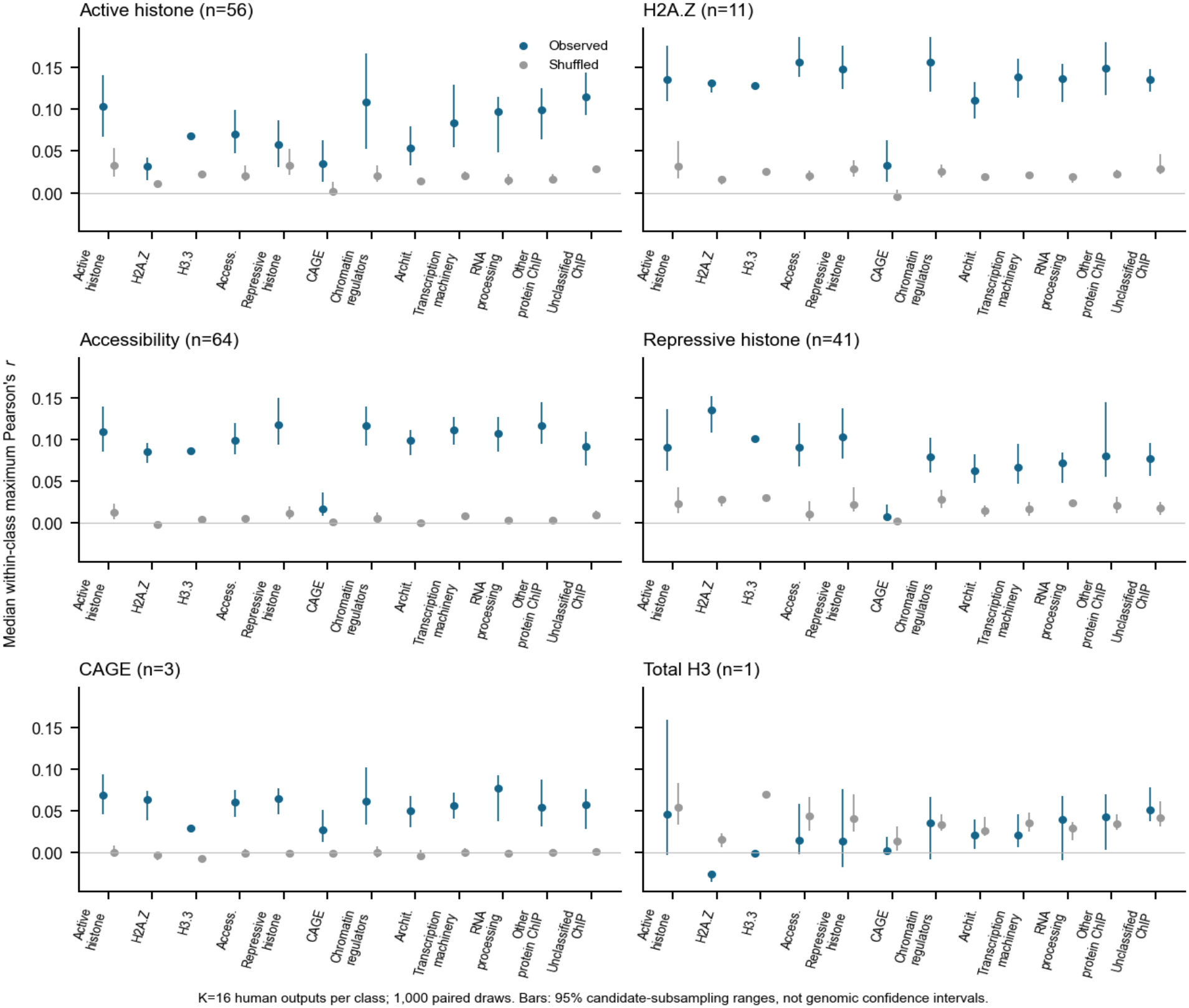
Zero-shot cross-species correlations from human to *Arabidopsis thaliana* persist after equalizing human donor-class representation. Zero-shot Pearson’s *r* correlations between human Enformer outputs and experimentally measured *Arabidopsis thaliana* regulatory profiles after controlling for differences in human donor-class size. Each panel represents an *A. thaliana* regulatory feature class, with human donor classes shown along the x-axis. For each of 1,000 paired subsampling iterations, 16 human outputs were sampled per donor class (*K* = 16), and the maximum correlation with each plant target was calculated. Within each iteration, values were summarized as the median within-class maximum Pearson’s *r* across plant targets; points show the mean of these medians across 1,000 iterations. Blue points represent observed correlations, and gray points represent correlations obtained using a genomic-shuffled control. Vertical bars indicate the central 95% range across candidate-subsampling iterations, reflecting sensitivity to human output selection rather than genomic confidence intervals. Sample sizes (*n*) indicate the number of *A. thaliana* targets in each regulatory class.

**Extended Data Fig. 4:**
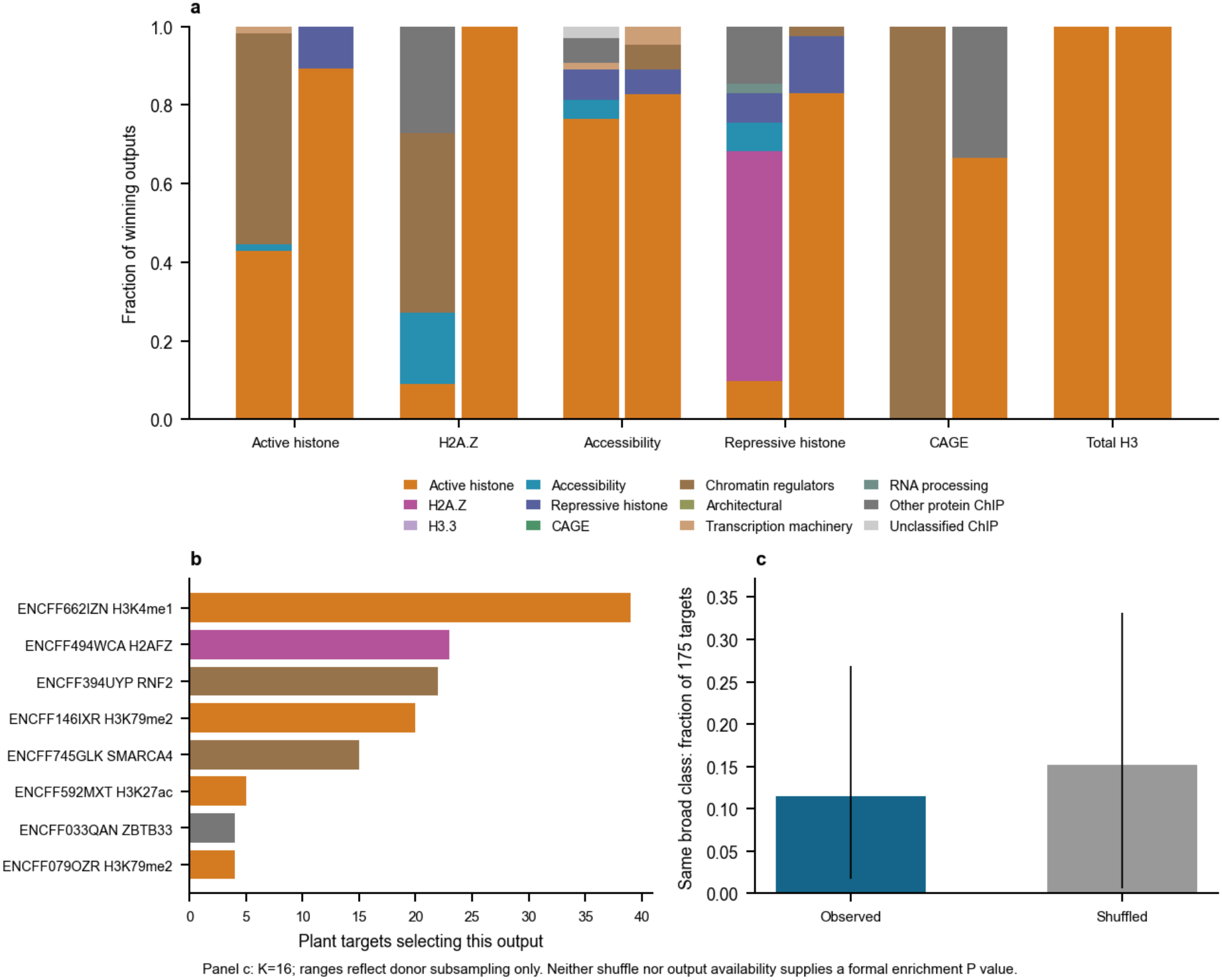
Human model output contributions and regulatory class correspondence in zero-shot transfer to *Arabidopsis thaliana*. **a**, Distribution of human Enformer output classes providing the highest zero-shot Pearson’s *r* correlation for each *Arabidopsis thaliana* regulatory target, comparing observed genomic sequences (left) with a genomic-shuffled control (right). Stacked bars indicate the fraction of plant targets whose best-matching human output belongs to each donor class. **b**, Individual human outputs most frequently selected as the highest-correlating match across plant regulatory targets, showing the number of targets selecting each output. Bar colors indicate the corresponding human donor class. **c**, Fraction of plant targets whose best-matching human output belongs to the same broad regulatory class, following equalization of human donor-class representation by subsampling 16 outputs per class (*K* = 16). Bars show observed and shuffled class correspondence across 175 eligible plant targets, with vertical ranges reflecting variation across donor-subsampling iterations rather than genomic confidence intervals. A single genomic shuffle was used, and no formal statistical significance or enrichment tests were performed.

**Extended Data Fig. 5:**
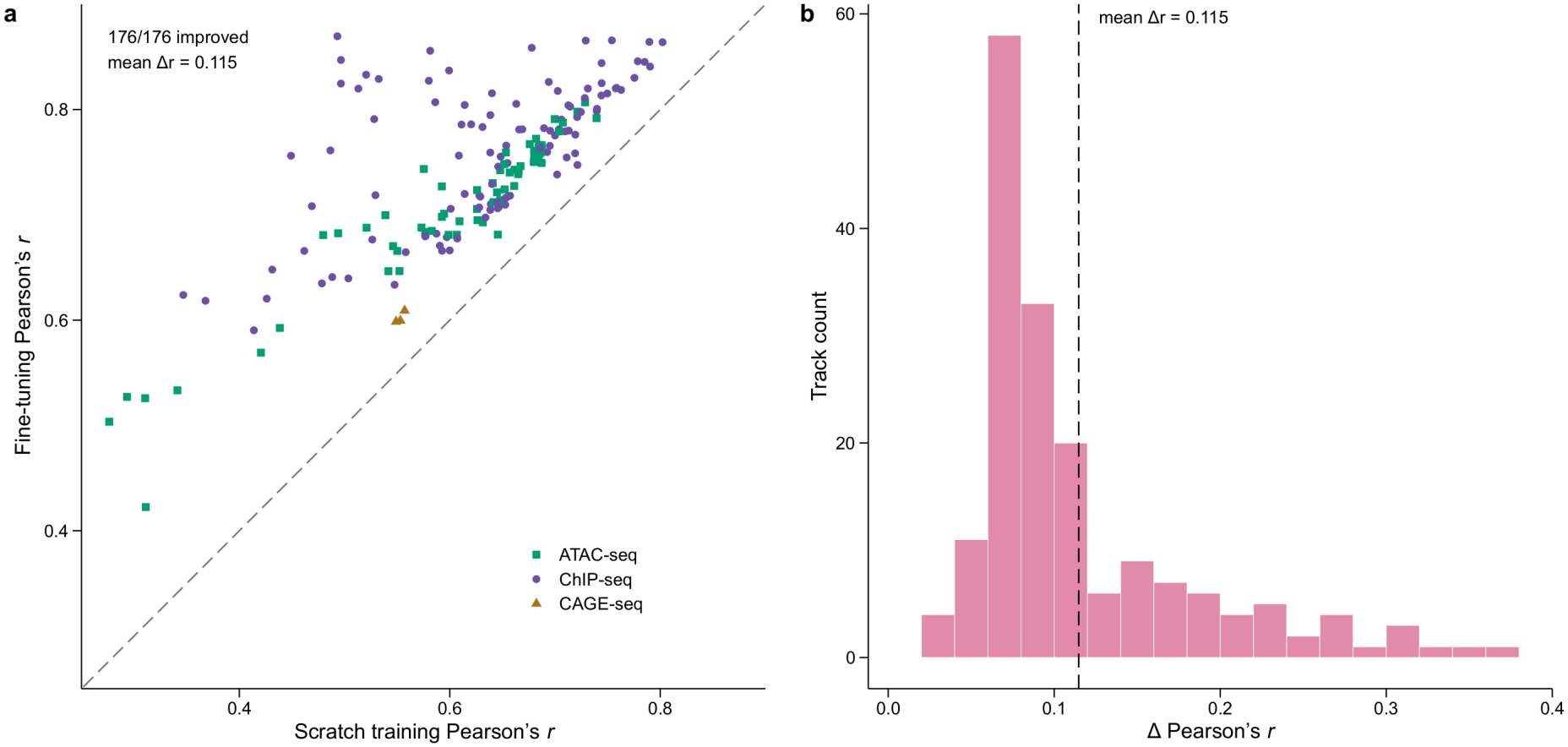
Fine-tuning outperforms training Enformer from scratch on *Arabidopsis thaliana* regulatory data. **a**, Pearson’s *r* for each of 176 regulatory tracks after training Enformer from scratch versus fine-tuning the mammalian-pretrained model on the same *A. thaliana* data. Each point represents one track and is colored and shaped by assay type (ATAC-seq = green square; ChIP-seq = purple circle; CAGE-seq = brown triangle). The dashed diagonal indicates equal performance between approaches; all 176 tracks show higher predictive performance after fine-tuning. **b**, Distribution of the change in Pearson’s *r* (fine-tuning minus scratch training) across the 176 tracks. The dashed line indicates the mean improvement (Δ*r* = 0.115).

**Extended Data Fig. 6:**
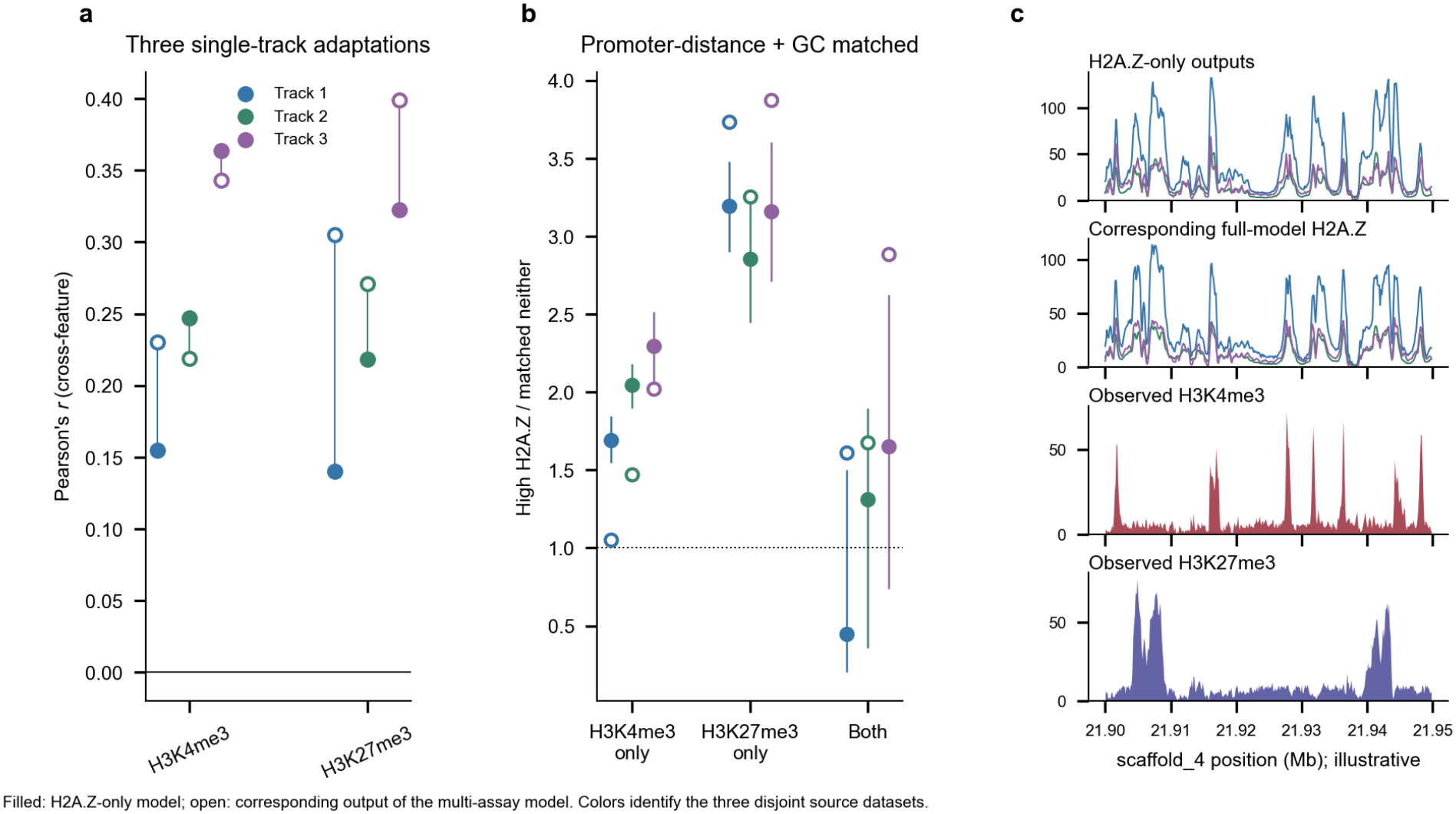
Single-assay *Arabidopsis thaliana* H2A.Z adaptation captures regulatory features in *Arabidopsis lyrata*. **a**, Cross-species Pearson’s *r* correlations between predicted H2A.Z signals and experimentally measured H3K4me3 and H3K27me3 profiles in *Arabidopsis lyrata*. Three separate single-track adaptations were trained using disjoint A. thaliana H2A.Z datasets, all with seed 42. Filled circles represent H2A.Z-only models, and open circles represent the corresponding H2A.Z outputs from the full multi-assay model. **b**, Enrichment of high predicted H2A.Z signal in 128-bp A. lyrata bins with high measured H3K4me3 signal only, high H3K27me3 signal only, or both, relative to neither-mark bins matched by chromosome, promoter distance and GC content. High signal denotes the upper 10% of processed signal; measured-mark categories include threshold ties and exclude zeros. Vertical bars show 95% percentile intervals from 200 within-chromosome block-bootstrap draws using approximately 1-Mb blocks. The dashed horizontal line indicates an enrichment ratio of 1. **c**, Representative genomic interval on *A. lyrata* scaffold 4 showing predicted H2A.Z signals from the three single-track adaptations and their corresponding full-model outputs, alongside experimentally measured H3K4me3 and H3K27me3 profiles. Colors distinguish the three independent source datasets throughout.

**Supplementary Table 1:**
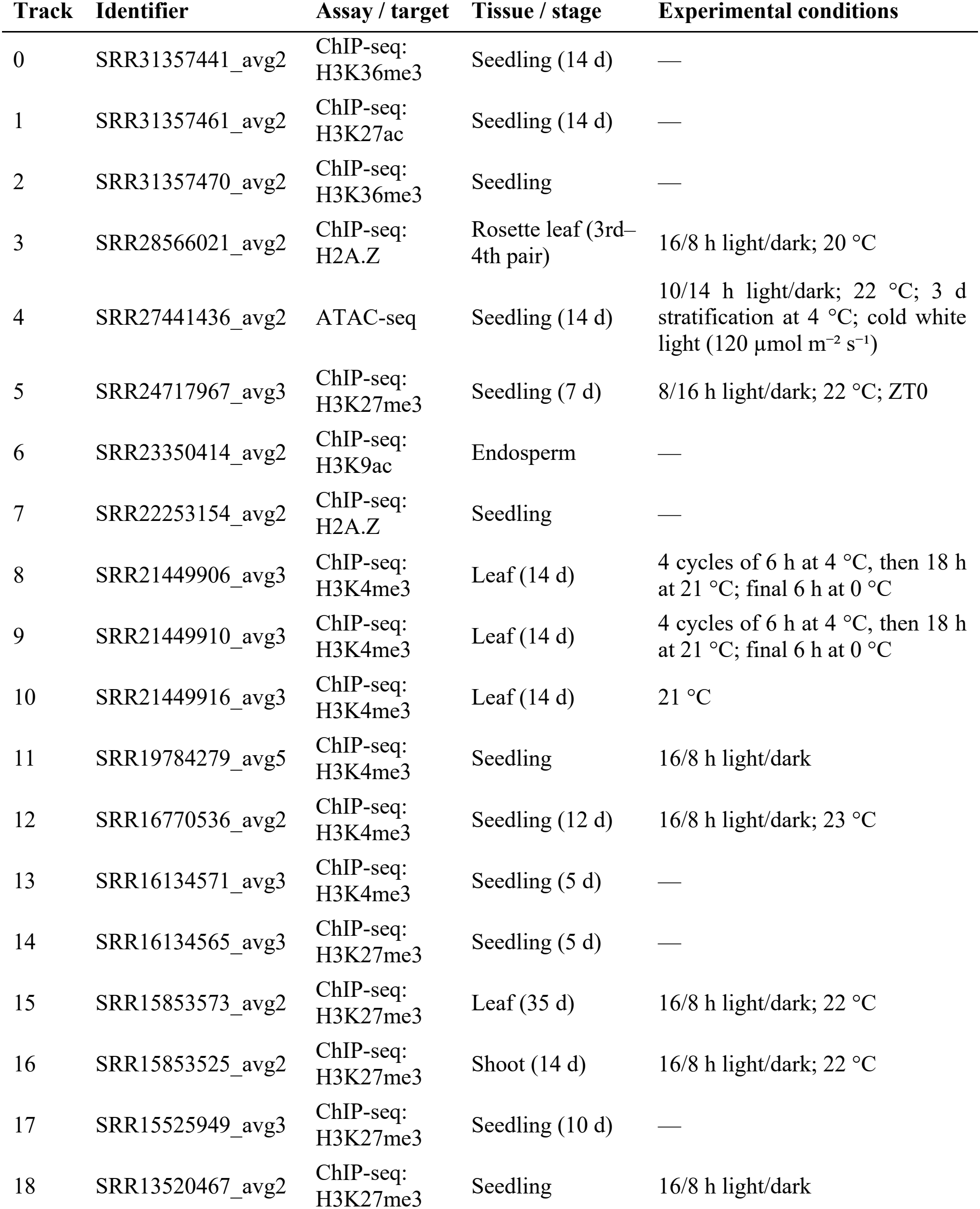
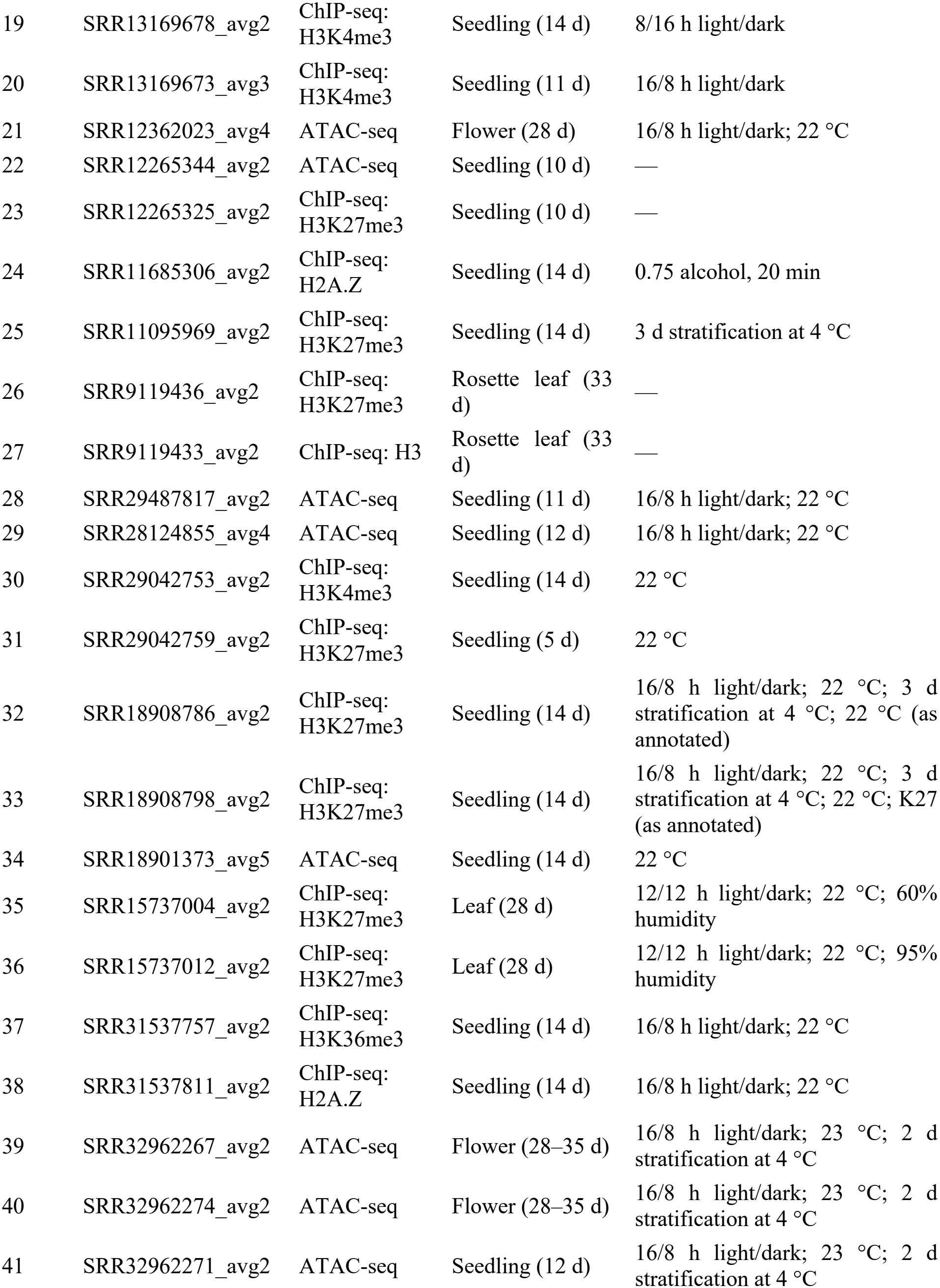
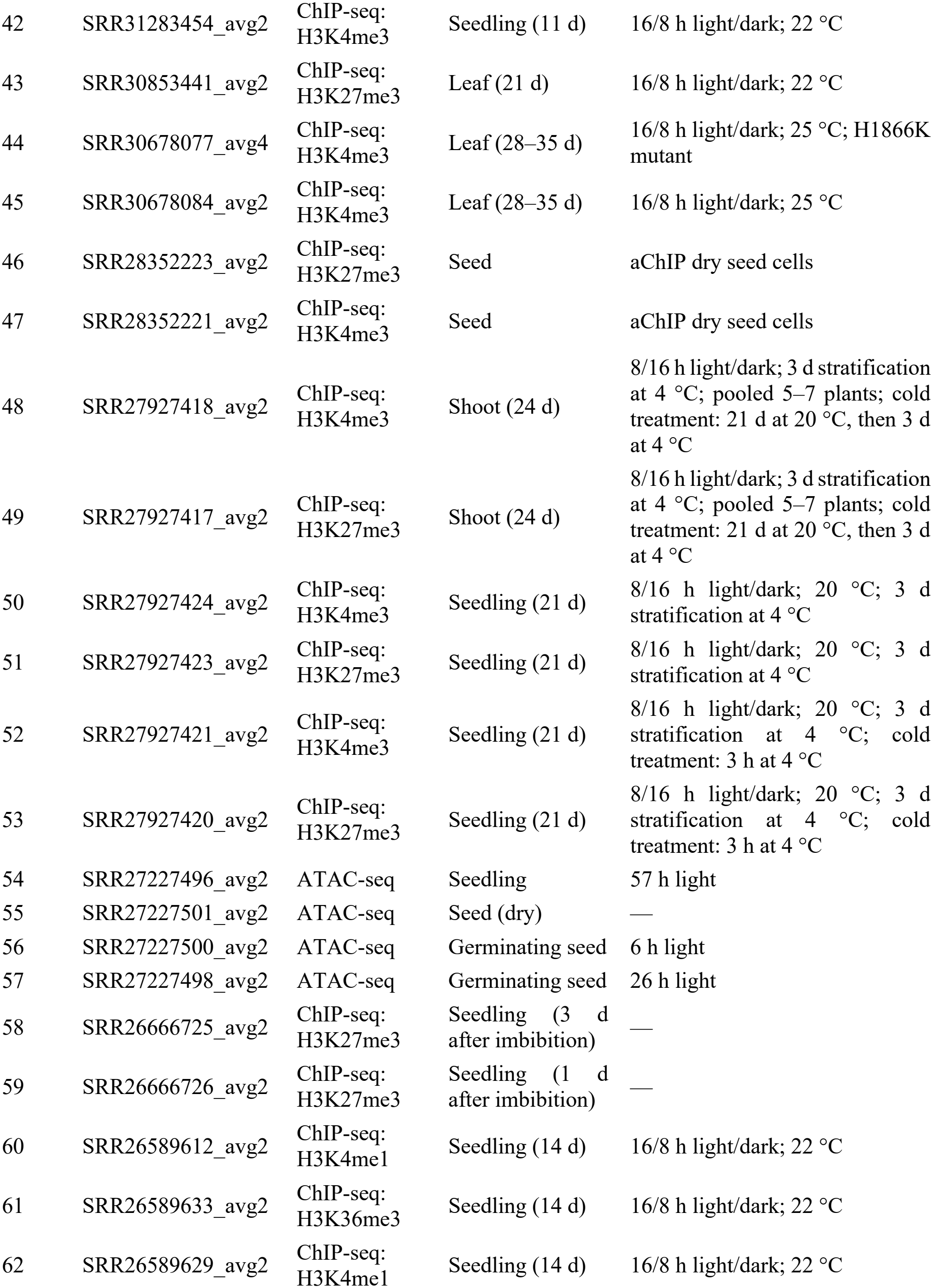
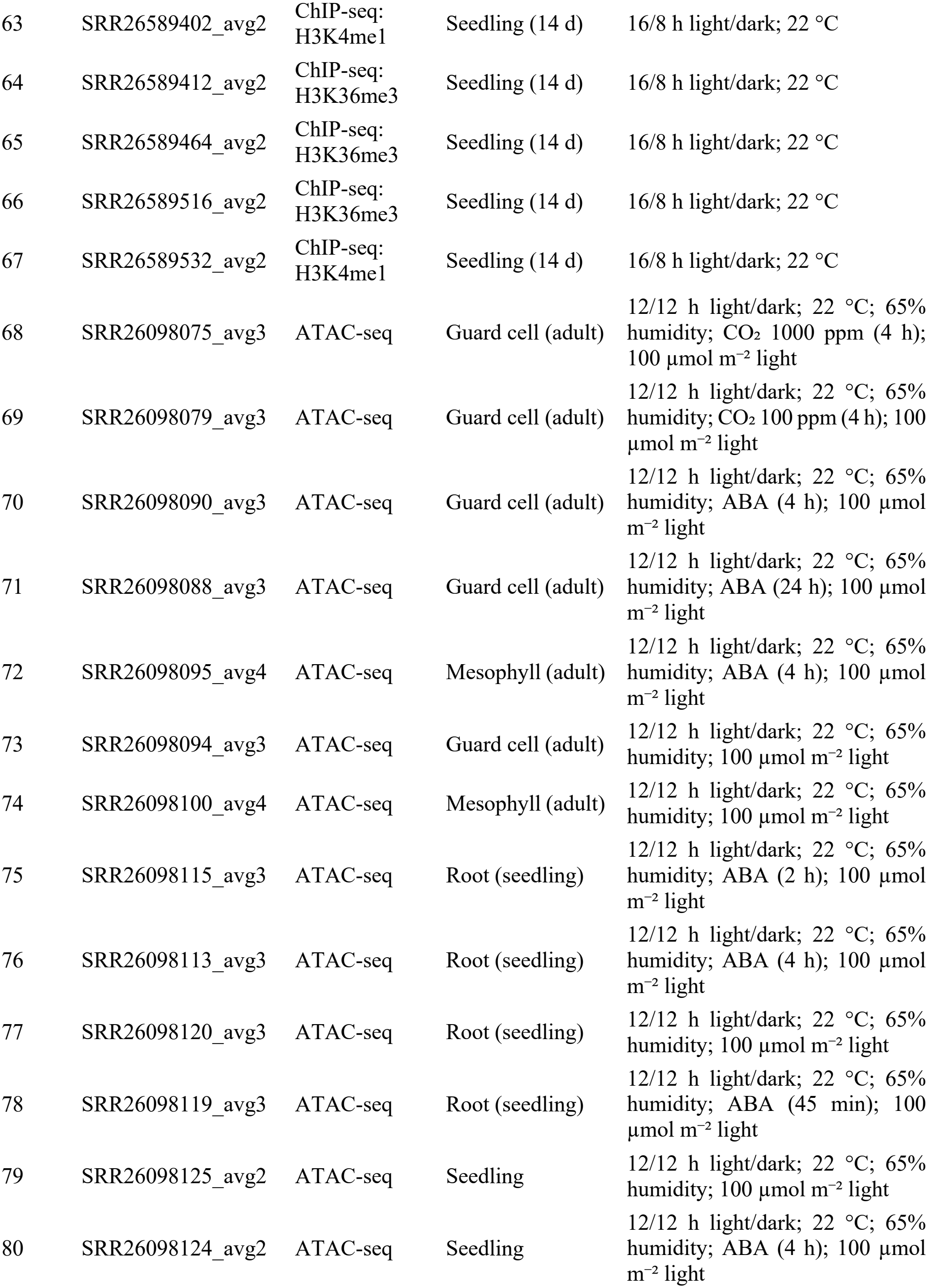
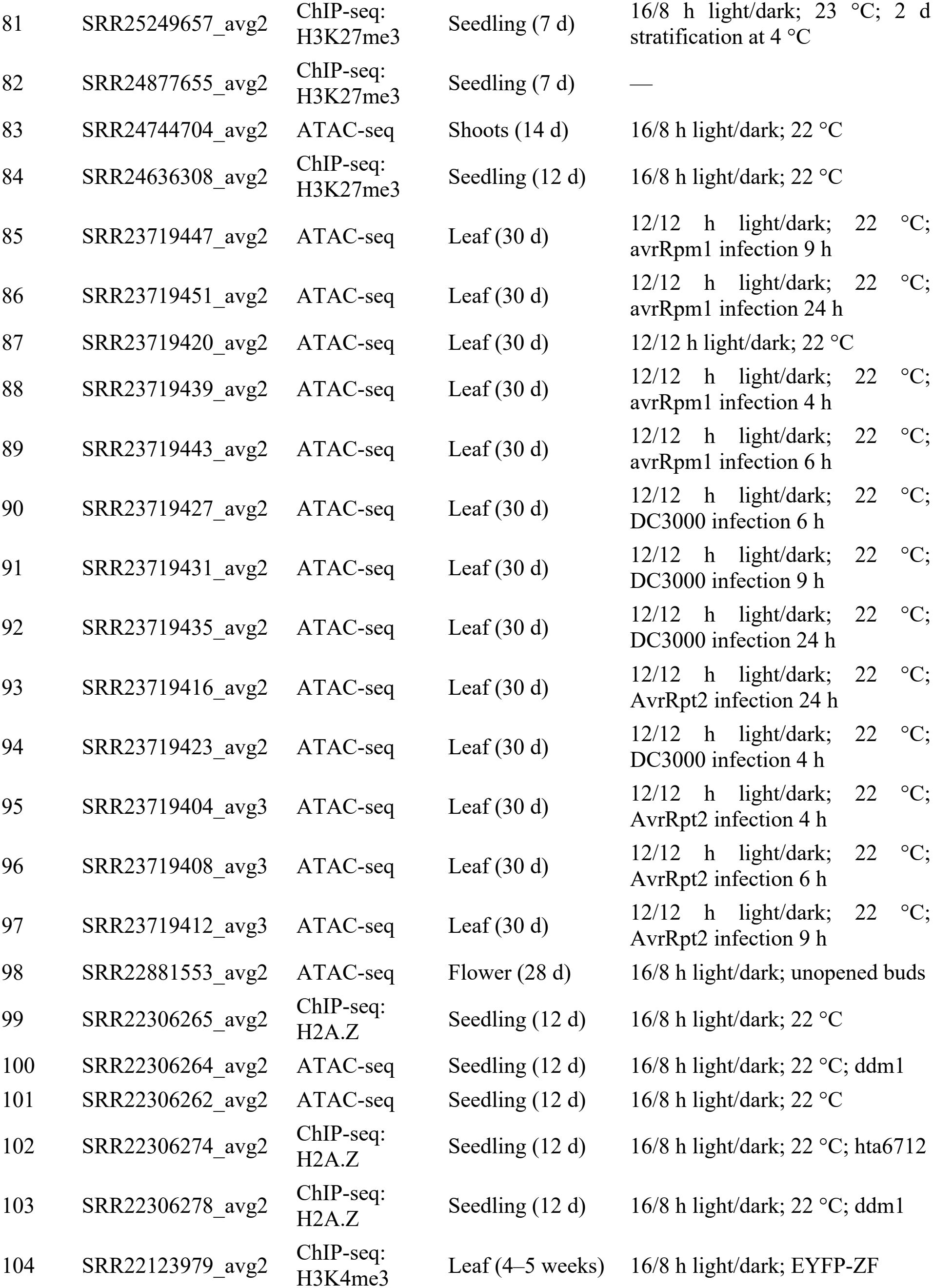
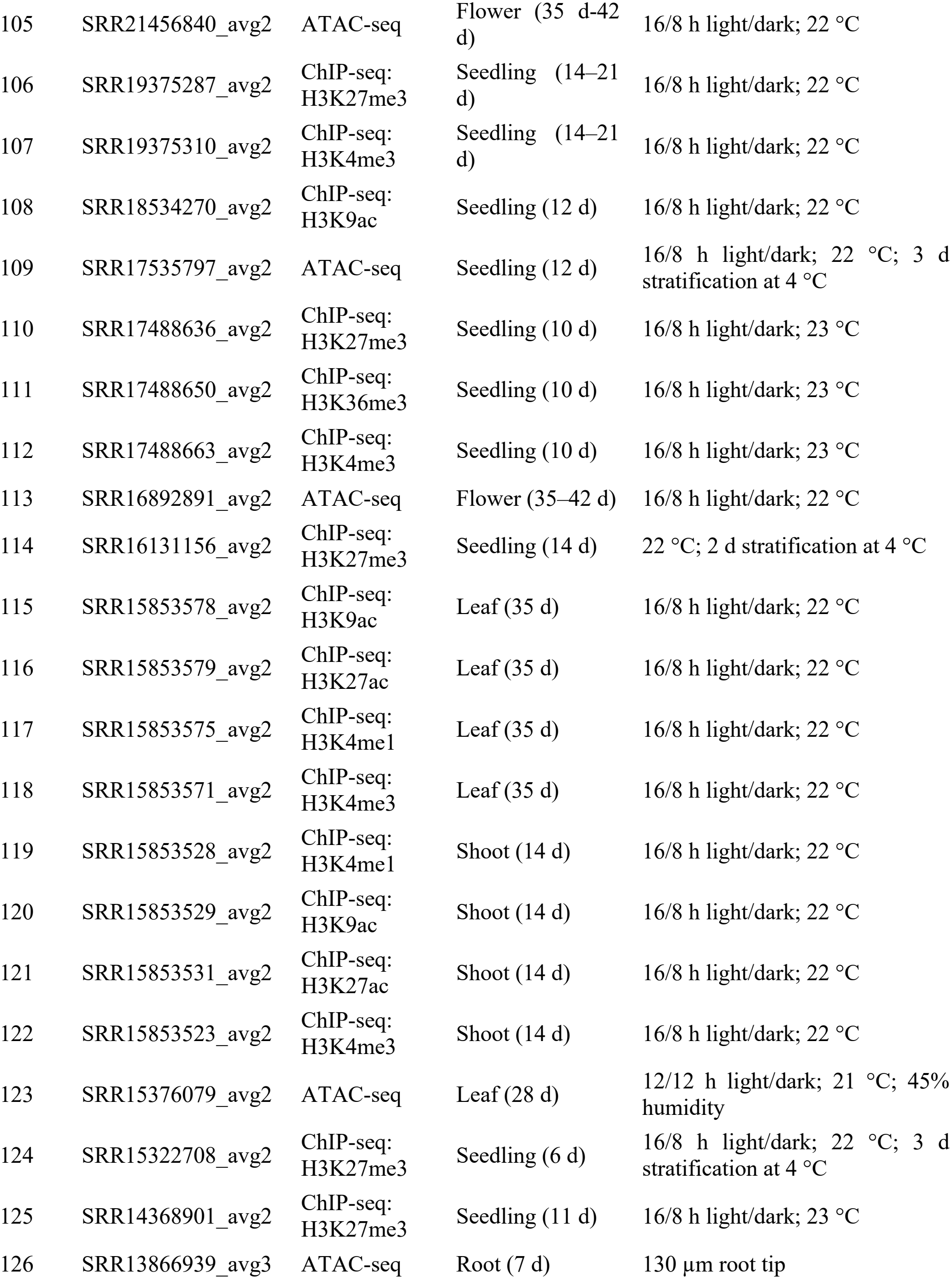
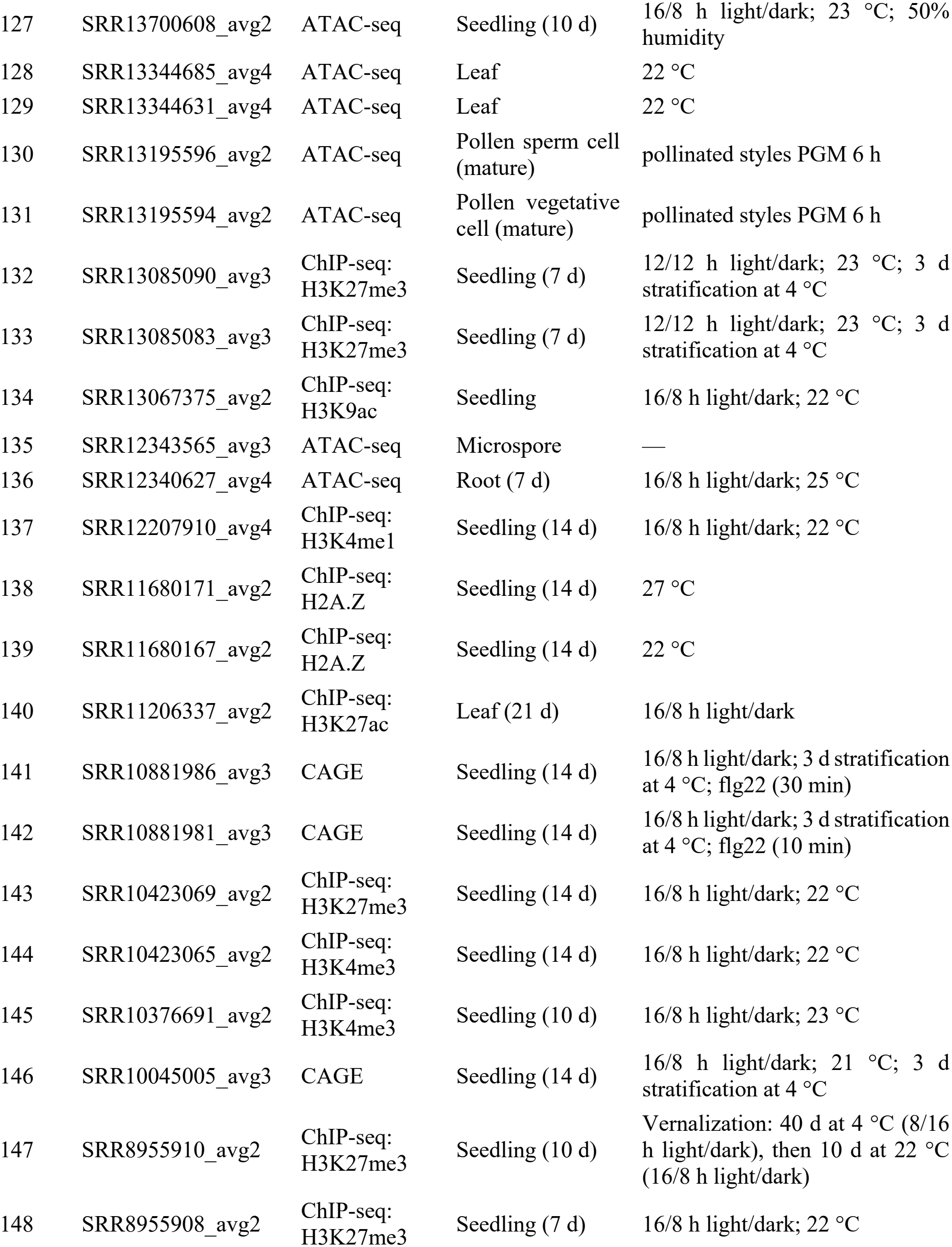
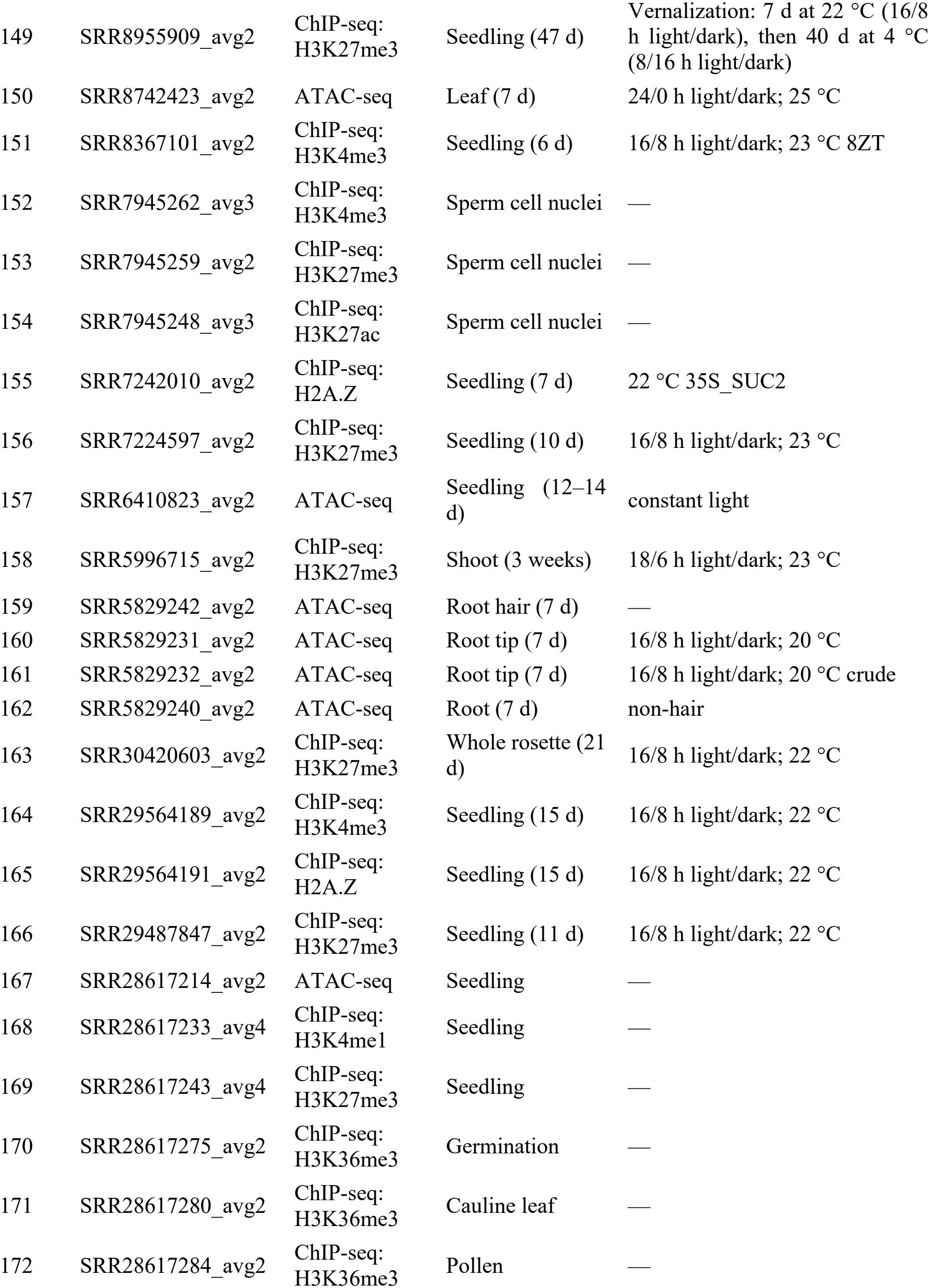
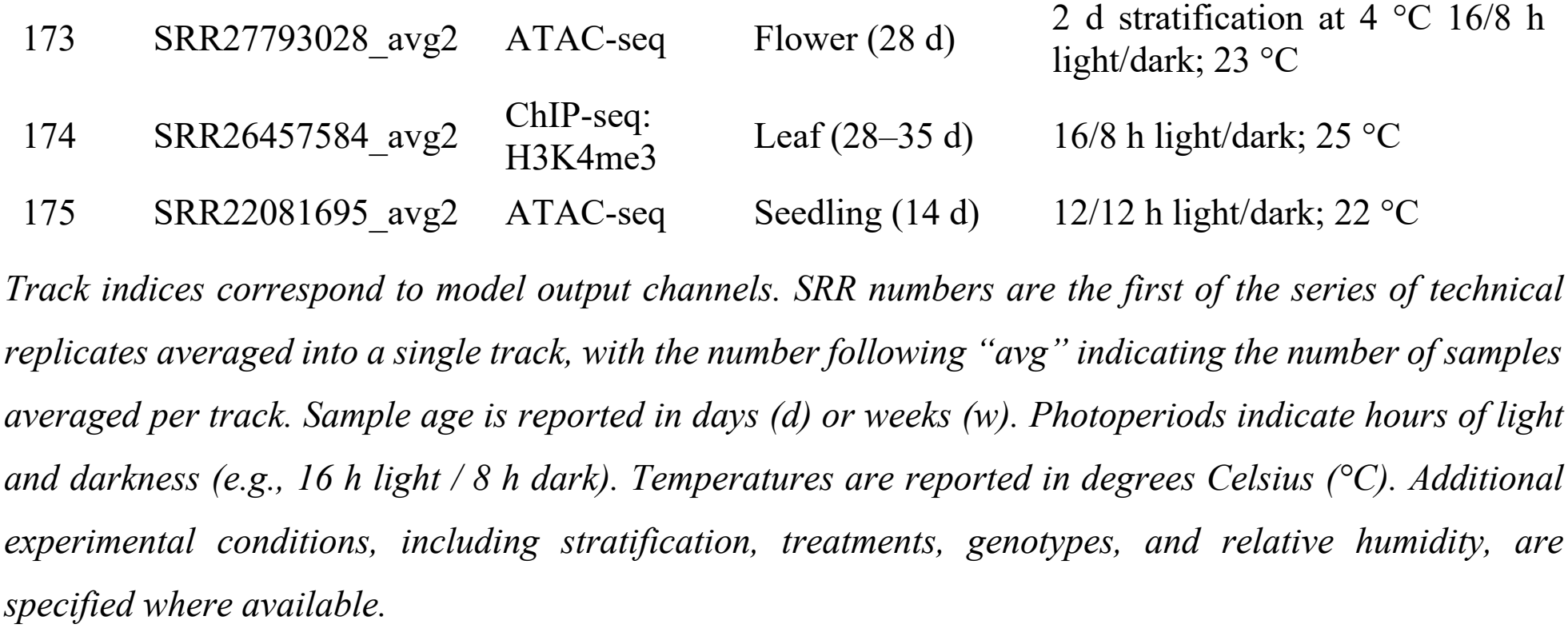
*Arabidopsis thaliana* functional genomics tracks used in Phytoformer.

| **Track** | **Identifier** | **Assay / target** | **Tissue / stage** | **Experimental conditions** |
|---|---|---|---|---|
| 0 | SRR31357441_avg2 | ChIP-seq: H3K36me3 | Seedling (14 d) | — |
| 1 | SRR31357461_avg2 | ChIP-seq: H3K27ac | Seedling (14 d) | — |
| 2 | SRR31357470_avg2 | ChIP-seq: H3K36me3 | Seedling | — |
| 3 | SRR28566021_avg2 | ChIP-seq: H2A.Z | Rosette leaf (3rd–4th pair) | 16/8 h light/dark; 20 °C |
| 4 | SRR27441436_avg2 | ATAC-seq | Seedling (14 d) | 10/14 h light/dark; 22 °C; 3 d stratification at 4 °C; cold white light (120 µmol m<sup>-2</sup> s<sup>-1</sup>) |
| 5 | SRR24717967_avg3 | ChIP-seq: H3K27me3 | Seedling (7 d) | 8/16 h light/dark; 22 °C; ZT0 |
| 6 | SRR23350414_avg2 | ChIP-seq: H3K9ac | Endosperm | — |
| 7 | SRR22253154_avg2 | ChIP-seq: H2A.Z | Seedling | — |
| 8 | SRR21449906_avg3 | ChIP-seq: H3K4me3 | Leaf (14 d) | 4 cycles of 6 h at 4 °C, then 18 h at 21 °C; final 6 h at 0 °C |
| 9 | SRR21449910_avg3 | ChIP-seq: H3K4me3 | Leaf (14 d) | 4 cycles of 6 h at 4 °C, then 18 h at 21 °C; final 6 h at 0 °C |
| 10 | SRR21449916_avg3 | ChIP-seq: H3K4me3 | Leaf (14 d) | 21 °C |
| 11 | SRR19784279_avg5 | ChIP-seq: H3K4me3 | Seedling | 16/8 h light/dark |
| 12 | SRR16770536_avg2 | ChIP-seq: H3K4me3 | Seedling (12 d) | 16/8 h light/dark; 23 °C |
| 13 | SRR16134571_avg3 | ChIP-seq: H3K4me3 | Seedling (5 d) | — |
| 14 | SRR16134565_avg3 | ChIP-seq: H3K27me3 | Seedling (5 d) | — |
| 15 | SRR15853573_avg2 | ChIP-seq: H3K27me3 | Leaf (35 d) | 16/8 h light/dark; 22 °C |
| 16 | SRR15853525_avg2 | ChIP-seq: H3K27me3 | Shoot (14 d) | 16/8 h light/dark; 22 °C |
| 17 | SRR15525949_avg3 | ChIP-seq: H3K27me3 | Seedling (10 d) | — |
| 18 | SRR13520467_avg2 | ChIP-seq: H3K27me3 | Seedling | 16/8 h light/dark |
| 19 | SRR13169678_avg2 | ChIP-seq: H3K4me3 | Seedling (14 d) | 8/16 h light/dark |
| 20 | SRR13169673_avg3 | ChIP-seq: H3K4me3 | Seedling (11 d) | 16/8 h light/dark |
| 21 | SRR12362023_avg4 | ATAC-seq | Flower (28 d) | 16/8 h light/dark; 22 °C |
| 22 | SRR12265344_avg2 | ATAC-seq | Seedling (10 d) | — |
| 23 | SRR12265325_avg2 | ChIP-seq: H3K27me3 | Seedling (10 d) | — |
| 24 | SRR11685306_avg2 | ChIP-seq: H2A.Z | Seedling (14 d) | 0.75 alcohol, 20 min |
| 25 | SRR11095969_avg2 | ChIP-seq: H3K27me3 | Seedling (14 d) | 3 d stratification at 4 °C |
| 26 | SRR9119436_avg2 | ChIP-seq: H3K27me3 | Rosette leaf (33 d) | — |
| 27 | SRR9119433_avg2 | ChIP-seq: H3 | Rosette leaf (33 d) | — |
| 28 | SRR29487817_avg2 | ATAC-seq | Seedling (11 d) | 16/8 h light/dark; 22 °C |
| 29 | SRR28124855_avg4 | ATAC-seq | Seedling (12 d) | 16/8 h light/dark; 22 °C |
| 30 | SRR29042753_avg2 | ChIP-seq: H3K4me3 | Seedling (14 d) | 22 °C |
| 31 | SRR29042759_avg2 | ChIP-seq: H3K27me3 | Seedling (5 d) | 22 °C |
| 32 | SRR18908786_avg2 | ChIP-seq: H3K27me3 | Seedling (14 d) | 16/8 h light/dark; 22 °C; 3 d stratification at 4 °C; 22 °C (as annotated) |
| 33 | SRR18908798_avg2 | ChIP-seq: H3K27me3 | Seedling (14 d) | 16/8 h light/dark; 22 °C; 3 d stratification at 4 °C; 22 °C; K27 (as annotated) |
| 34 | SRR18901373_avg5 | ATAC-seq | Seedling (14 d) | 22 °C |
| 35 | SRR15737004_avg2 | ChIP-seq: H3K27me3 | Leaf (28 d) | 12/12 h light/dark; 22 °C; 60% humidity |
| 36 | SRR15737012_avg2 | ChIP-seq: H3K27me3 | Leaf (28 d) | 12/12 h light/dark; 22 °C; 95% humidity |
| 37 | SRR31537757_avg2 | ChIP-seq: H3K36me3 | Seedling (14 d) | 16/8 h light/dark; 22 °C |
| 38 | SRR31537811_avg2 | ChIP-seq: H2A.Z | Seedling (14 d) | 16/8 h light/dark; 22 °C |
| 39 | SRR32962267_avg2 | ATAC-seq | Flower (28–35 d) | 16/8 h light/dark; 23 °C; 2 d stratification at 4 °C |
| 40 | SRR32962274_avg2 | ATAC-seq | Flower (28–35 d) | 16/8 h light/dark; 23 °C; 2 d stratification at 4 °C |
| 41 | SRR32962271_avg2 | ATAC-seq | Seedling (12 d) | 16/8 h light/dark; 23 °C; 2 d stratification at 4 °C |
| 42 | SRR31283454_avg2 | ChIP-seq: H3K4me3 | Seedling (11 d) | 16/8 h light/dark; 22 °C |
| 43 | SRR30853441_avg2 | ChIP-seq: H3K27me3 | Leaf (21 d) | 16/8 h light/dark; 22 °C |
| 44 | SRR30678077_avg4 | ChIP-seq: H3K4me3 | Leaf (28–35 d) | 16/8 h light/dark; 25 °C; H1866K mutant |
| 45 | SRR30678084_avg2 | ChIP-seq: H3K4me3 | Leaf (28–35 d) | 16/8 h light/dark; 25 °C |
| 46 | SRR28352223_avg2 | ChIP-seq: H3K27me3 | Seed | aChIP dry seed cells |
| 47 | SRR28352221_avg2 | ChIP-seq: H3K4me3 | Seed | aChIP dry seed cells |
| 48 | SRR27927418_avg2 | ChIP-seq: H3K4me3 | Shoot (24 d) | 8/16 h light/dark; 3 d stratification at 4 °C; pooled 5–7 plants; cold treatment: 21 d at 20 °C, then 3 d at 4 °C |
| 49 | SRR27927417_avg2 | ChIP-seq: H3K27me3 | Shoot (24 d) | 8/16 h light/dark; 3 d stratification at 4 °C; pooled 5–7 plants; cold treatment: 21 d at 20 °C, then 3 d at 4 °C |
| 50 | SRR27927424_avg2 | ChIP-seq: H3K4me3 | Seedling (21 d) | 8/16 h light/dark; 20 °C; 3 d stratification at 4 °C |
| 51 | SRR27927423_avg2 | ChIP-seq: H3K27me3 | Seedling (21 d) | 8/16 h light/dark; 20 °C; 3 d stratification at 4 °C |
| 52 | SRR27927421_avg2 | ChIP-seq: H3K4me3 | Seedling (21 d) | 8/16 h light/dark; 20 °C; 3 d stratification at 4 °C; cold treatment: 3 h at 4 °C |
| 53 | SRR27927420_avg2 | ChIP-seq: H3K27me3 | Seedling (21 d) | 8/16 h light/dark; 20 °C; 3 d stratification at 4 °C; cold treatment: 3 h at 4 °C |
| 54 | SRR27227496_avg2 | ATAC-seq | Seedling | 57 h light |
| 55 | SRR27227501_avg2 | ATAC-seq | Seed (dry) | — |
| 56 | SRR27227500_avg2 | ATAC-seq | Germinating seed | 6 h light |
| 57 | SRR27227498_avg2 | ATAC-seq | Germinating seed | 26 h light |
| 58 | SRR26666725_avg2 | ChIP-seq: H3K27me3 | Seedling (3 d after imbibition) | — |
| 59 | SRR26666726_avg2 | ChIP-seq: H3K27me3 | Seedling (1 d after imbibition) | — |
| 60 | SRR26589612_avg2 | ChIP-seq: H3K4me1 | Seedling (14 d) | 16/8 h light/dark; 22 °C |
| 61 | SRR26589633_avg2 | ChIP-seq: H3K36me3 | Seedling (14 d) | 16/8 h light/dark; 22 °C |
| 62 | SRR26589629_avg2 | ChIP-seq: H3K4me1 | Seedling (14 d) | 16/8 h light/dark; 22 °C |
| 63 | SRR26589402_avg2 | ChIP-seq: H3K4me1 | Seedling (14 d) | 16/8 h light/dark; 22 °C |
| 64 | SRR26589412_avg2 | ChIP-seq: H3K36me3 | Seedling (14 d) | 16/8 h light/dark; 22 °C |
| 65 | SRR26589464_avg2 | ChIP-seq: H3K36me3 | Seedling (14 d) | 16/8 h light/dark; 22 °C |
| 66 | SRR26589516_avg2 | ChIP-seq: H3K36me3 | Seedling (14 d) | 16/8 h light/dark; 22 °C |
| 67 | SRR26589532_avg2 | ChIP-seq: H3K4me1 | Seedling (14 d) | 16/8 h light/dark; 22 °C |
| 68 | SRR26098075_avg3 | ATAC-seq | Guard cell (adult) | 12/12 h light/dark; 22 °C; 65% humidity; CO<sub>2</sub> 1000 ppm (4 h); 100 µmol m<sup>-2</sup> light |
| 69 | SRR26098079_avg3 | ATAC-seq | Guard cell (adult) | 12/12 h light/dark; 22 °C; 65% humidity; CO<sub>2</sub> 100 ppm (4 h); 100 µmol m<sup>-2</sup> light |
| 70 | SRR26098090_avg3 | ATAC-seq | Guard cell (adult) | 12/12 h light/dark; 22 °C; 65% humidity; ABA (4 h); 100 µmol m<sup>-2</sup> light |
| 71 | SRR26098088_avg3 | ATAC-seq | Guard cell (adult) | 12/12 h light/dark; 22 °C; 65% humidity; ABA (24 h); 100 µmol m<sup>-2</sup> light |
| 72 | SRR26098095_avg4 | ATAC-seq | Mesophyll (adult) | 12/12 h light/dark; 22 °C; 65% humidity; ABA (4 h); 100 µmol m<sup>-2</sup> light |
| 73 | SRR26098094_avg3 | ATAC-seq | Guard cell (adult) | 12/12 h light/dark; 22 °C; 65% humidity; 100 µmol m<sup>-2</sup> light |
| 74 | SRR26098100_avg4 | ATAC-seq | Mesophyll (adult) | 12/12 h light/dark; 22 °C; 65% humidity; 100 µmol m<sup>-2</sup> light |
| 75 | SRR26098115_avg3 | ATAC-seq | Root (seedling) | 12/12 h light/dark; 22 °C; 65% humidity; ABA (2 h); 100 µmol m<sup>-2</sup> light |
| 76 | SRR26098113_avg3 | ATAC-seq | Root (seedling) | 12/12 h light/dark; 22 °C; 65% humidity; ABA (4 h); 100 µmol m<sup>-2</sup> light |
| 77 | SRR26098120_avg3 | ATAC-seq | Root (seedling) | 12/12 h light/dark; 22 °C; 65% humidity; 100 µmol m<sup>-2</sup> light |
| 78 | SRR26098119_avg3 | ATAC-seq | Root (seedling) | 12/12 h light/dark; 22 °C; 65% humidity; ABA (45 min); 100 µmol m<sup>-2</sup> light |
| 79 | SRR26098125_avg2 | ATAC-seq | Seedling | 12/12 h light/dark; 22 °C; 65% humidity; 100 µmol m<sup>-2</sup> light |
| 80 | SRR26098124_avg2 | ATAC-seq | Seedling | 12/12 h light/dark; 22 °C; 65% humidity; ABA (4 h); 100 µmol m<sup>-2</sup> light |
| 81 | SRR25249657_avg2 | ChIP-seq: H3K27me3 | Seedling (7 d) | 16/8 h light/dark; 23 °C; 2 d stratification at 4 °C |
| 82 | SRR24877655_avg2 | ChIP-seq: H3K27me3 | Seedling (7 d) | — |
| 83 | SRR24744704_avg2 | ATAC-seq | Shoots (14 d) | 16/8 h light/dark; 22 °C |
| 84 | SRR24636308_avg2 | ChIP-seq: H3K27me3 | Seedling (12 d) | 16/8 h light/dark; 22 °C |
| 85 | SRR23719447_avg2 | ATAC-seq | Leaf (30 d) | 12/12 h light/dark; 22 °C; avrRpm1 infection 9 h |
| 86 | SRR23719451_avg2 | ATAC-seq | Leaf (30 d) | 12/12 h light/dark; 22 °C; avrRpm1 infection 24 h |
| 87 | SRR23719420_avg2 | ATAC-seq | Leaf (30 d) | 12/12 h light/dark; 22 °C |
| 88 | SRR23719439_avg2 | ATAC-seq | Leaf (30 d) | 12/12 h light/dark; 22 °C; avrRpm1 infection 4 h |
| 89 | SRR23719443_avg2 | ATAC-seq | Leaf (30 d) | 12/12 h light/dark; 22 °C; avrRpm1 infection 6 h |
| 90 | SRR23719427_avg2 | ATAC-seq | Leaf (30 d) | 12/12 h light/dark; 22 °C; DC3000 infection 6 h |
| 91 | SRR23719431_avg2 | ATAC-seq | Leaf (30 d) | 12/12 h light/dark; 22 °C; DC3000 infection 9 h |
| 92 | SRR23719435_avg2 | ATAC-seq | Leaf (30 d) | 12/12 h light/dark; 22 °C; DC3000 infection 24 h |
| 93 | SRR23719416_avg2 | ATAC-seq | Leaf (30 d) | 12/12 h light/dark; 22 °C; AvrRpt2 infection 24 h |
| 94 | SRR23719423_avg2 | ATAC-seq | Leaf (30 d) | 12/12 h light/dark; 22 °C; DC3000 infection 4 h |
| 95 | SRR23719404_avg3 | ATAC-seq | Leaf (30 d) | 12/12 h light/dark; 22 °C; AvrRpt2 infection 4 h |
| 96 | SRR23719408_avg3 | ATAC-seq | Leaf (30 d) | 12/12 h light/dark; 22 °C; AvrRpt2 infection 6 h |
| 97 | SRR23719412_avg3 | ATAC-seq | Leaf (30 d) | 12/12 h light/dark; 22 °C; AvrRpt2 infection 9 h |
| 98 | SRR22881553_avg2 | ATAC-seq | Flower (28 d) | 16/8 h light/dark; unopened buds |
| 99 | SRR22306265_avg2 | ChIP-seq: H2A.Z | Seedling (12 d) | 16/8 h light/dark; 22 °C |
| 100 | SRR22306264_avg2 | ATAC-seq | Seedling (12 d) | 16/8 h light/dark; 22 °C; ddm1 |
| 101 | SRR22306262_avg2 | ATAC-seq | Seedling (12 d) | 16/8 h light/dark; 22 °C |
| 102 | SRR22306274_avg2 | ChIP-seq: H2A.Z | Seedling (12 d) | 16/8 h light/dark; 22 °C; hta6712 |
| 103 | SRR22306278_avg2 | ChIP-seq: H2A.Z | Seedling (12 d) | 16/8 h light/dark; 22 °C; ddm1 |
| 104 | SRR22123979_avg2 | ChIP-seq: H3K4me3 | Leaf (4–5 weeks) | 16/8 h light/dark; EYFP-ZF |
| 105 | SRR21456840_avg2 | ATAC-seq | Flower (35 d-42 d) | 16/8 h light/dark; 22 °C |
| 106 | SRR19375287_avg2 | ChIP-seq: H3K27me3 | Seedling (14–21 d) | 16/8 h light/dark; 22 °C |
| 107 | SRR19375310_avg2 | ChIP-seq: H3K4me3 | Seedling (14–21 d) | 16/8 h light/dark; 22 °C |
| 108 | SRR18534270_avg2 | ChIP-seq: H3K9ac | Seedling (12 d) | 16/8 h light/dark; 22 °C |
| 109 | SRR17535797_avg2 | ATAC-seq | Seedling (12 d) | 16/8 h light/dark; 22 °C; 3 d stratification at 4 °C |
| 110 | SRR17488636_avg2 | ChIP-seq: H3K27me3 | Seedling (10 d) | 16/8 h light/dark; 23 °C |
| 111 | SRR17488650_avg2 | ChIP-seq: H3K36me3 | Seedling (10 d) | 16/8 h light/dark; 23 °C |
| 112 | SRR17488663_avg2 | ChIP-seq: H3K4me3 | Seedling (10 d) | 16/8 h light/dark; 23 °C |
| 113 | SRR16892891_avg2 | ATAC-seq | Flower (35–42 d) | 16/8 h light/dark; 22 °C |
| 114 | SRR16131156_avg2 | ChIP-seq: H3K27me3 | Seedling (14 d) | 22 °C; 2 d stratification at 4 °C |
| 115 | SRR15853578_avg2 | ChIP-seq: H3K9ac | Leaf (35 d) | 16/8 h light/dark; 22 °C |
| 116 | SRR15853579_avg2 | ChIP-seq: H3K27ac | Leaf (35 d) | 16/8 h light/dark; 22 °C |
| 117 | SRR15853575_avg2 | ChIP-seq: H3K4me1 | Leaf (35 d) | 16/8 h light/dark; 22 °C |
| 118 | SRR15853571_avg2 | ChIP-seq: H3K4me3 | Leaf (35 d) | 16/8 h light/dark; 22 °C |
| 119 | SRR15853528_avg2 | ChIP-seq: H3K4me1 | Shoot (14 d) | 16/8 h light/dark; 22 °C |
| 120 | SRR15853529_avg2 | ChIP-seq: H3K9ac | Shoot (14 d) | 16/8 h light/dark; 22 °C |
| 121 | SRR15853531_avg2 | ChIP-seq: H3K27ac | Shoot (14 d) | 16/8 h light/dark; 22 °C |
| 122 | SRR15853523_avg2 | ChIP-seq: H3K4me3 | Shoot (14 d) | 16/8 h light/dark; 22 °C |
| 123 | SRR15376079_avg2 | ATAC-seq | Leaf (28 d) | 12/12 h light/dark; 21 °C; 45% humidity |
| 124 | SRR15322708_avg2 | ChIP-seq: H3K27me3 | Seedling (6 d) | 16/8 h light/dark; 22 °C; 3 d stratification at 4 °C |
| 125 | SRR14368901_avg2 | ChIP-seq: H3K27me3 | Seedling (11 d) | 16/8 h light/dark; 23 °C |
| 126 | SRR13866939_avg3 | ATAC-seq | Root (7 d) | 130 µm root tip |
| 127 | SRR13700608_avg2 | ATAC-seq | Seedling (10 d) | 16/8 h light/dark; 23 °C; 50% humidity |
| 128 | SRR13344685_avg4 | ATAC-seq | Leaf | 22 °C |
| 129 | SRR13344631_avg4 | ATAC-seq | Leaf | 22 °C |
| 130 | SRR13195596_avg2 | ATAC-seq | Pollen sperm cell (mature) | pollinated styles PGM 6 h |
| 131 | SRR13195594_avg2 | ATAC-seq | Pollen vegetative cell (mature) | pollinated styles PGM 6 h |
| 132 | SRR13085090_avg3 | ChIP-seq: H3K27me3 | Seedling (7 d) | 12/12 h light/dark; 23 °C; 3 d stratification at 4 °C |
| 133 | SRR13085083_avg3 | ChIP-seq: H3K27me3 | Seedling (7 d) | 12/12 h light/dark; 23 °C; 3 d stratification at 4 °C |
| 134 | SRR13067375_avg2 | ChIP-seq: H3K9ac | Seedling | 16/8 h light/dark; 22 °C |
| 135 | SRR12343565_avg3 | ATAC-seq | Microspore | — |
| 136 | SRR12340627_avg4 | ATAC-seq | Root (7 d) | 16/8 h light/dark; 25 °C |
| 137 | SRR12207910_avg4 | ChIP-seq: H3K4me1 | Seedling (14 d) | 16/8 h light/dark; 22 °C |
| 138 | SRR11680171_avg2 | ChIP-seq: H2A.Z | Seedling (14 d) | 27 °C |
| 139 | SRR11680167_avg2 | ChIP-seq: H2A.Z | Seedling (14 d) | 22 °C |
| 140 | SRR11206337_avg2 | ChIP-seq: H3K27ac | Leaf (21 d) | 16/8 h light/dark |
| 141 | SRR10881986_avg3 | CAGE | Seedling (14 d) | 16/8 h light/dark; 3 d stratification at 4 °C; flg22 (30 min) |
| 142 | SRR10881981_avg3 | CAGE | Seedling (14 d) | 16/8 h light/dark; 3 d stratification at 4 °C; flg22 (10 min) |
| 143 | SRR10423069_avg2 | ChIP-seq: H3K27me3 | Seedling (14 d) | 16/8 h light/dark; 22 °C |
| 144 | SRR10423065_avg2 | ChIP-seq: H3K4me3 | Seedling (14 d) | 16/8 h light/dark; 22 °C |
| 145 | SRR10376691_avg2 | ChIP-seq: H3K4me3 | Seedling (10 d) | 16/8 h light/dark; 23 °C |
| 146 | SRR10045005_avg3 | CAGE | Seedling (14 d) | 16/8 h light/dark; 21 °C; 3 d stratification at 4 °C |
| 147 | SRR8955910_avg2 | ChIP-seq: H3K27me3 | Seedling (10 d) | Vernalization: 40 d at 4 °C (8/16 h light/dark), then 10 d at 22 °C (16/8 h light/dark) |
| 148 | SRR8955908_avg2 | ChIP-seq: H3K27me3 | Seedling (7 d) | 16/8 h light/dark; 22 °C |
| 149 | SRR8955909_avg2 | ChIP-seq: H3K27me3 | Seedling (47 d) | Vernalization: 7 d at 22 °C (16/8 h light/dark), then 40 d at 4 °C (8/16 h light/dark) |
| 150 | SRR8742423_avg2 | ATAC-seq | Leaf (7 d) | 24/0 h light/dark; 25 °C |
| 151 | SRR8367101_avg2 | ChIP-seq: H3K4me3 | Seedling (6 d) | 16/8 h light/dark; 23 °C 8ZT |
| 152 | SRR7945262_avg3 | ChIP-seq: H3K4me3 | Sperm cell nuclei | — |
| 153 | SRR7945259_avg2 | ChIP-seq: H3K27me3 | Sperm cell nuclei | — |
| 154 | SRR7945248_avg3 | ChIP-seq: H3K27ac | Sperm cell nuclei | — |
| 155 | SRR7242010_avg2 | ChIP-seq: H2A.Z | Seedling (7 d) | 22 °C 35S_SUC2 |
| 156 | SRR7224597_avg2 | ChIP-seq: H3K27me3 | Seedling (10 d) | 16/8 h light/dark; 23 °C |
| 157 | SRR6410823_avg2 | ATAC-seq | Seedling (12–14 d) | constant light |
| 158 | SRR5996715_avg2 | ChIP-seq: H3K27me3 | Shoot (3 weeks) | 18/6 h light/dark; 23 °C |
| 159 | SRR5829242_avg2 | ATAC-seq | Root hair (7 d) | — |
| 160 | SRR5829231_avg2 | ATAC-seq | Root tip (7 d) | 16/8 h light/dark; 20 °C |
| 161 | SRR5829232_avg2 | ATAC-seq | Root tip (7 d) | 16/8 h light/dark; 20 °C crude |
| 162 | SRR5829240_avg2 | ATAC-seq | Root (7 d) | non-hair |
| 163 | SRR30420603_avg2 | ChIP-seq: H3K27me3 | Whole rosette (21 d) | 16/8 h light/dark; 22 °C |
| 164 | SRR29564189_avg2 | ChIP-seq: H3K4me3 | Seedling (15 d) | 16/8 h light/dark; 22 °C |
| 165 | SRR29564191_avg2 | ChIP-seq: H2A.Z | Seedling (15 d) | 16/8 h light/dark; 22 °C |
| 166 | SRR29487847_avg2 | ChIP-seq: H3K27me3 | Seedling (11 d) | 16/8 h light/dark; 22 °C |
| 167 | SRR28617214_avg2 | ATAC-seq | Seedling | — |
| 168 | SRR28617233_avg4 | ChIP-seq: H3K4me1 | Seedling | — |
| 169 | SRR28617243_avg4 | ChIP-seq: H3K27me3 | Seedling | — |
| 170 | SRR28617275_avg2 | ChIP-seq: H3K36me3 | Germination | — |
| 171 | SRR28617280_avg2 | ChIP-seq: H3K36me3 | Cauline leaf | — |
| 172 | SRR28617284_avg2 | ChIP-seq: H3K36me3 | Pollen | — |
| 173 | SRR27793028_avg2 | ATAC-seq | Flower (28 d) | 2 d stratification at 4 °C 16/8 h light/dark; 23 °C |
| 174 | SRR26457584_avg2 | ChIP-seq: H3K4me3 | Leaf (28–35 d) | 16/8 h light/dark; 25 °C |
| 175 | SRR22081695_avg2 | ATAC-seq | Seedling (14 d) | 12/12 h light/dark; 22 °C |

*Track indices correspond to model output channels. SRR numbers are the first of the series of technical replicates averaged into a single track, with the number following “avg” indicating the number of samples averaged per track. Sample age is reported in days (d) or weeks (w). Photoperiods indicate hours of light and darkness (e.g., 16 h light / 8 h dark). Temperatures are reported in degrees Celsius (°C). Additional experimental conditions, including stratification, treatments, genotypes, and relative humidity, are specified where available.*

**Supplementary Table 2:** *Arabidopsis lyrata* functional genomics tracks used in Phytoformer.

| **Track** | **Identifier** | **Assay / target** | **Tissue / stage** | **Experimental conditions** |
|---|---|---|---|---|
| 0 | SRR1162931_avg2 | ChIP-seq: H3K27me3 | Young leaves | 16 h light / 8 h dark; 22.5 °C |
| 1 | SRR1162929_avg2 | ChIP-seq: H3K4me3 | Young leaves | 16 h light / 8 h dark; 22.5 °C |

*Track indices correspond to model output channels. SRR numbers are the first of the series of technical replicates averaged into a single track, with the number following “avg” indicating the number of samples averaged per track. Sample age is reported in days (d) or weeks (w). Photoperiods indicate hours of light and darkness (e.g., 16 h light / 8 h dark). Temperatures are reported in degrees Celsius (°C). Additional experimental conditions, including stratification, treatments, genotypes, and relative humidity, are specified where available.*

## Notes

https://zenodo.org/records/20388787

https://github.com/Scrumpis/phytoformer

### Competing Interest Statement

The authors have declared no competing interest.

